# AGAP2-L is essential for activity-dependent bulk endocytosis

**DOI:** 10.64898/2026.12.02.770719

**Authors:** Jessica C. Pierce, Andrew Frey, Matthias Trost, Noboru H. Komiyama, Michael A. Cousin

**Affiliations:** Institute for Neuroscience and Cardiovascular Research, Queens Medical Research Institute, 47 Little France Crescent, University of Edinburgh, Edinburgh, Scotland, United Kingdom, EH16 4TJ; Simons Initiative for the Developing Brain, Queens Medical Research Institute, 47 Little France Crescent, University of Edinburgh, Edinburgh, Scotland, United Kingdom, EH16 4TJ; Muir Maxwell Epilepsy Centre, Queens Medical Research Institute, 47 Little France Crescent, University of Edinburgh, Edinburgh, Scotland, United Kingdom, EH16 4TJ; Newcastle University Biosciences Institute, Faculty of Medical Sciences, Newcastle upon Tyne, UK, NE2 4HH; Newcastle University Translational and Clinical Research Institute, Faculty of Medical Sciences, Newcastle upon Tyne, UK, NE2 4HH; Division of Molecular and Cellular Function, Faculty of Biology, Medicine and Health, University of Manchester, M13 9PT

## Abstract

Activity-dependent bulk endocytosis (ADBE) is the dominant mode of endocytosis at the presynapse during elevated neuronal activity. ArfGAP with GTPase binding domain, ankyrin repeat and PH domain 2 (AGAP2) is implicated in this endocytosis mode, since the key ADBE regulator glycogen synthase kinase-3 controls its interaction with the essential ADBE molecule phosphatidylinositol 4-kinase IIα. We exploited primary hippocampal cultures of *Agap2*^-/-^ neurons to reveal a defect in synaptic vesicle cargo retrieval only during intense activity, indicative of an ADBE defect. This ADBE defect was confirmed via optical and morphological analysis of activity-dependent uptake of the large fluid phase markers tetramethylrhodamine-dextran and horseradish peroxidase. Molecular replacement studies examining the two cytosolic isoforms of AGAP2, AGAP2-A and AGAP2-L revealed that AGAP2-L was essential for optimal ADBE, with its proline-rich and GTPase domains performing key roles. Therefore, AGAP2-L is an obligatory checkpoint in ADBE, potentially via control of GTPase-regulated interactions with presynaptic proteins.

## Introduction

The fidelity of brain communication is dependent on the precise coordination of circuit activity in response to external stimuli. Underpinning these events is synaptic transmission, in which neuronal activity at individual synapses is transduced into neurotransmitter release and subsequent postsynaptic responses. Neurotransmitter release is triggered via the activity-dependent fusion of neurotransmitter-containing synaptic vesicles (SVs) (Rizo, 2018). SV endocytosis is essential to sustain the limited pool of SVs at the presynapse, with specific modes recruited by different patterns of neuronal activity (Chanaday *et al*, 2019; Kononenko & Haucke, 2015). During increased neuronal activity, the dominant mode is activity-dependent bulk endocytosis (ADBE) which forms endosomes directly from the plasma membrane, with SVs generated from these structures in a clathrin-dependent mechanism (Cousin, 2017; Ivanova *et al*, 2021; Kokotos & Cousin, 2015; Kononenko *et al*, 2014).

A master regulator of ADBE is glycogen synthase kinase 3 (GSK3), since either its inhibition or depletion arrests this process (Clayton *et al*, 2010). GSK3 phosphorylates at least two essential substrates to control ADBE. The first is the large GTPase dynamin-1, the phosphorylation of which controls an obligatory interaction with the endocytosis protein syndapin-1 (Anggono *et al*, 2006; Clayton *et al*, 2009; Clayton *et al*., 2010; Imoto *et al*, 2022). The second is the enzyme phosphatidylinositol 4-kinase IIα (PI4KIIα), which interacts with five independent presynaptic proteins when phosphorylated by GSK3 (Blumrich *et al*, 2023). Both PI4KIIα phosphorylation and its GSK3-regulated interactions are essential for ADBE, and depletion of two of these PI4KIIα interaction clients (Calmodulin kinase like vesicle associated protein (CAMKV) and ArfGAP with GTPase binding domain, ankyrin repeat and PH domain 2 (AGAP2), greatly reduced in ADBE in primary neuronal culture (Blumrich *et al*., 2023).

AGAP2 (also known as phosphoinositide 3-kinase (PI3-kinase) enhancer (PIKE)) is encoded by *AGAP2*, and mutations in this gene have been linked to autism and neurodevelopmental disorders (De Rubeis *et al*, 2014; Granata *et al*, 2024; Guo *et al*, 2018; Iossifov *et al*, 2014; Rodin *et al*, 2021; Yuen *et al*, 2017; Zhou *et al*, 2022). Three AGAP2 isoforms are generated from *AGAP2,* namely AGAP2-S, AGAP2-A and AGAP2-L (Ahn *et al*, 2004b; Rong *et al*, 2003; Ye *et al*, 2000). AGAP2-L is the largest isoform, containing an N-terminal proline rich domain (PRD), a GTPase-like domain, a pleckstrin homology (PH) domain, an ArfGAP domain and two C-terminal ankyrin repeats (Rong *et al*., 2003). AGAP2-A has a similar structure, but lacks the N-terminal PRD and has an altered PH domain (Ahn *et al*., 2004b), whereas AGAP2-S is nuclear and only contains the PRD, GTPase and a partial PH domain (Ye *et al*., 2000). All isoforms perform key roles in a myriad of cellular processes including PI3-kinase and Akt signalling (Ahn *et al*., 2004b; Rong *et al*., 2003; Rong *et al*, 2004; Ye *et al*, 2002), neuroprotection (He *et al*, 2011; Tang *et al*, 2008; Tang & Ye, 2006), cancer (Ahn *et al*, 2004a; Cai *et al*, 2009; Knobbe *et al*, 2005; Liu *et al*, 2007; Qi *et al*, 2017), cell migration (Dwane *et al*, 2014; Zhu *et al*, 2009), organelle (Nie *et al*, 2005) and postsynaptic receptor trafficking (Chan *et al*, 2011; Wu *et al*, 2013).

Since ADBE requires both activity-dependent PI3-kinase / Akt signalling and GSK3-regulated interactions (Blumrich *et al*., 2023; Clayton *et al*., 2010; Smillie & Cousin, 2012), we hypothesised that AGAP2 may perform a critical role in this presynaptic endocytosis mode. To address this, we exploited a mouse model in which the *Agap2* gene was deleted (*Agap2*^-/-^). We reveal that AGAP2 is required for SV cargo retrieval at the presynapse only during intense neuronal activity and that ADBE is severely compromised in *Agap2*^-/-^ neurons. Furthermore, we discovered that the AGAP2-L isoform is essential for ADBE, with molecular replacement studies revealing critical roles for both its PRD and GTPase domain. Therefore, AGAP2-L is an essential effector within ADBE, most likely via GTPase-dependent interactions with presynaptic molecules.

## Results

### AGAP2 is localised at the presynapse

AGAP2 is implicated in ADBE via the direct requirement for activity-dependent PI3-kinase activity (Richards *et al*, 2004; Smillie & Cousin, 2012), its GSK3-regulated interaction with the essential ADBE molecule PI4KIIα and reduction of ADBE on its knockdown in cultured neurons (Blumrich *et al*., 2023). To confirm whether AGAP2 is required for ADBE, we first examined whether it is in the correct location to control this process. To determine this, we assessed its subcellular localisation using both immunofluorescence in primary neuronal cultures of hippocampal neurons and subcellular fractionation of rat brain.

Immunofluorescence labelling revealed a punctate distribution of AGAP2 in the processes of hippocampal neurons, which correlated with a marker of excitatory presynapses, the vesicular glutamate transporter vGLUT1 (Fig 1A, 1B). Furthermore, subcellular fractionation of rat brain revealed enrichment of AGAP2 in both presynaptic (P2) and SV (LP2) fractions, confirmed via the co-enrichment of the SV protein synaptophysin (Fig 1C). Finally, the developmental expression of AGAP2 tracked the expression of similar presynaptic markers in primary neuronal culture (Fig S1). Therefore, AGAP2 is in the correct location and is expressed at an appropriate developmental time point to perform a role at the presynapse.

**Figure 1:**
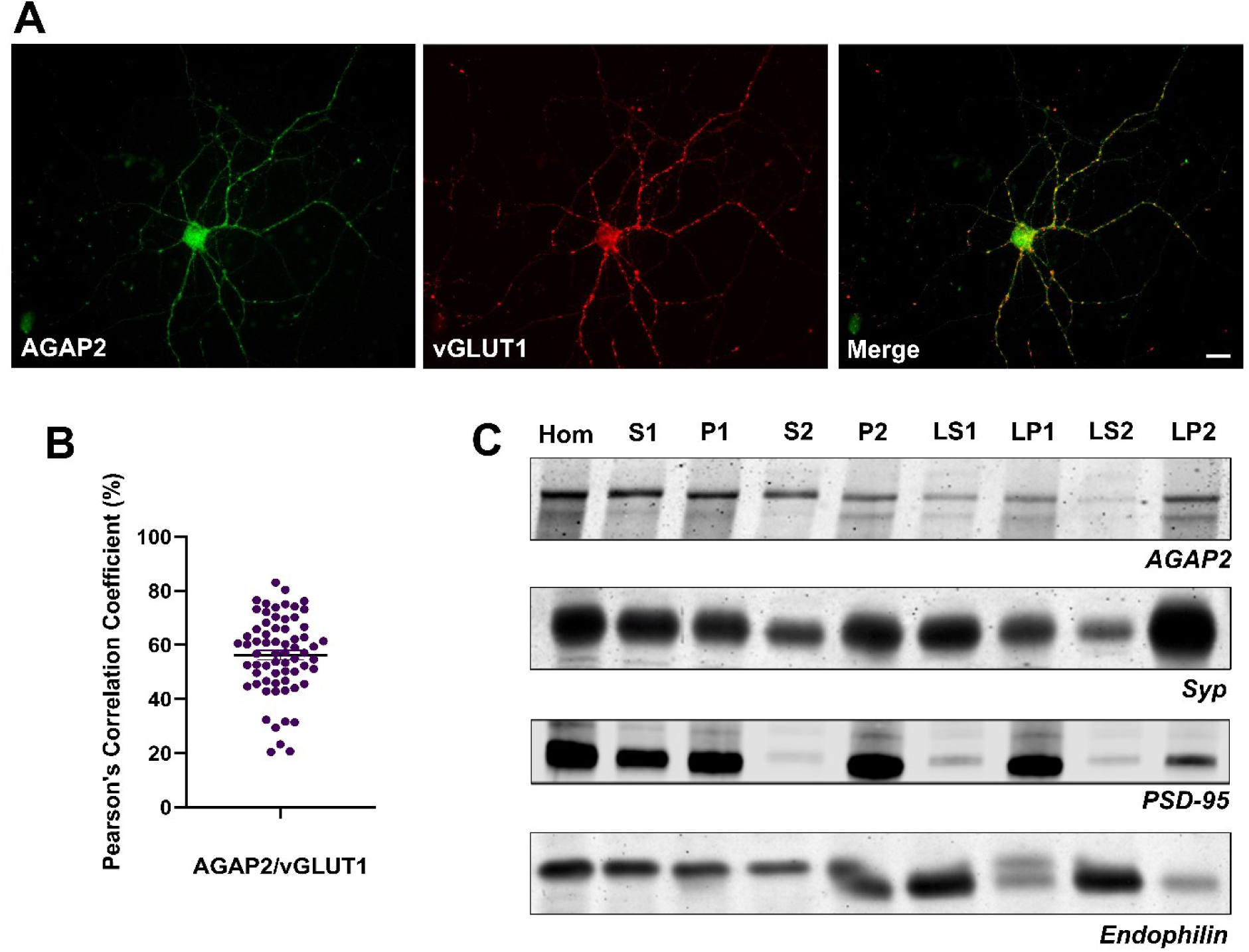
AGAP2 is localised at the presynapse. Primary hippocampal cultures of wild-type neurons (day *in vitro* 13) were subjected to immunofluorescence analysis. Cultures were co-stained for the presence of AGAP2 and vGLUT1. (**A**) Representative images of AGAP2 (left), vGLUT (middle) and overlaid staining (Merged) are displayed (scale bar = 15 μm). (**B**) Co-localisation analysis was performed to determine the presence of AGAP2 at vGLUT puncta using Pearson’s Correlation Coefficient. Values are displayed ± SEM. (**C**) Subcellular fractionation of wild-type adult rat brain was performed to generate the following fractions (Hom, homogenate; P1, tissue debris, nuclei, and large myelin fragments; S2, microsomes, mitochondria, and synaptosomes; P2, synaptosomes; LP1, synaptic membrane, mitochondria, and myelin fragments; LS2, synaptosome cytoplasm; LP2, SV fraction). AGAP2 is enriched in both the P2 and LP2 fractions. Endophilin, synaptophysin and PSD95 were used as cytosolic, SV and postsynaptic markers respectively.

### Agap2^-/-^ mice display subtle alterations in their presynaptic proteome

To reveal this potential role, we exploited a loss of function model, an AGAP2 knockout mouse (*Agap2*^-/-^). This mouse was generated via the insertion of a selection cassette between exons 4 and 5 of the *Agap2* gene, which generated a frameshift between exons 3 and 6, ablating expression of all AGAP2 isoforms (AGAP2-A, AGAP2-S and AGAP2-L, Fig S2A). *Agap2*^-/-^ mice were viable and born in Mendelian ratios when *Agap2*^+/-^ mice were bred. Both male and female *Agap2*^-/-^ mice developed typically into adulthood and exhibited normal body size, with both *Agap2*^-/-^ and *Agap2*^+/-^ mice displaying fertility comparable to wild-type mice. Furthermore, Nissl staining revealed no gross morphological defects at either the whole brain or hippocampal level (Fig S2B, S2C).

Since genomic ablation of *Agap2* did not impact gross brain structure, we next determined whether the expression of presynaptic molecules was altered. First, we assessed the levels of a number of presynaptic proteins with associated roles in SV recycling, in isolated nerve terminals derived from adult *Agap2*^-/-^ mice and wild-type (*Agap2*^+/+^) littermate controls (Fig 2A). No significant change was observed for any of these molecules when this analysis was performed (Fig 2B).

**Figure 2:**
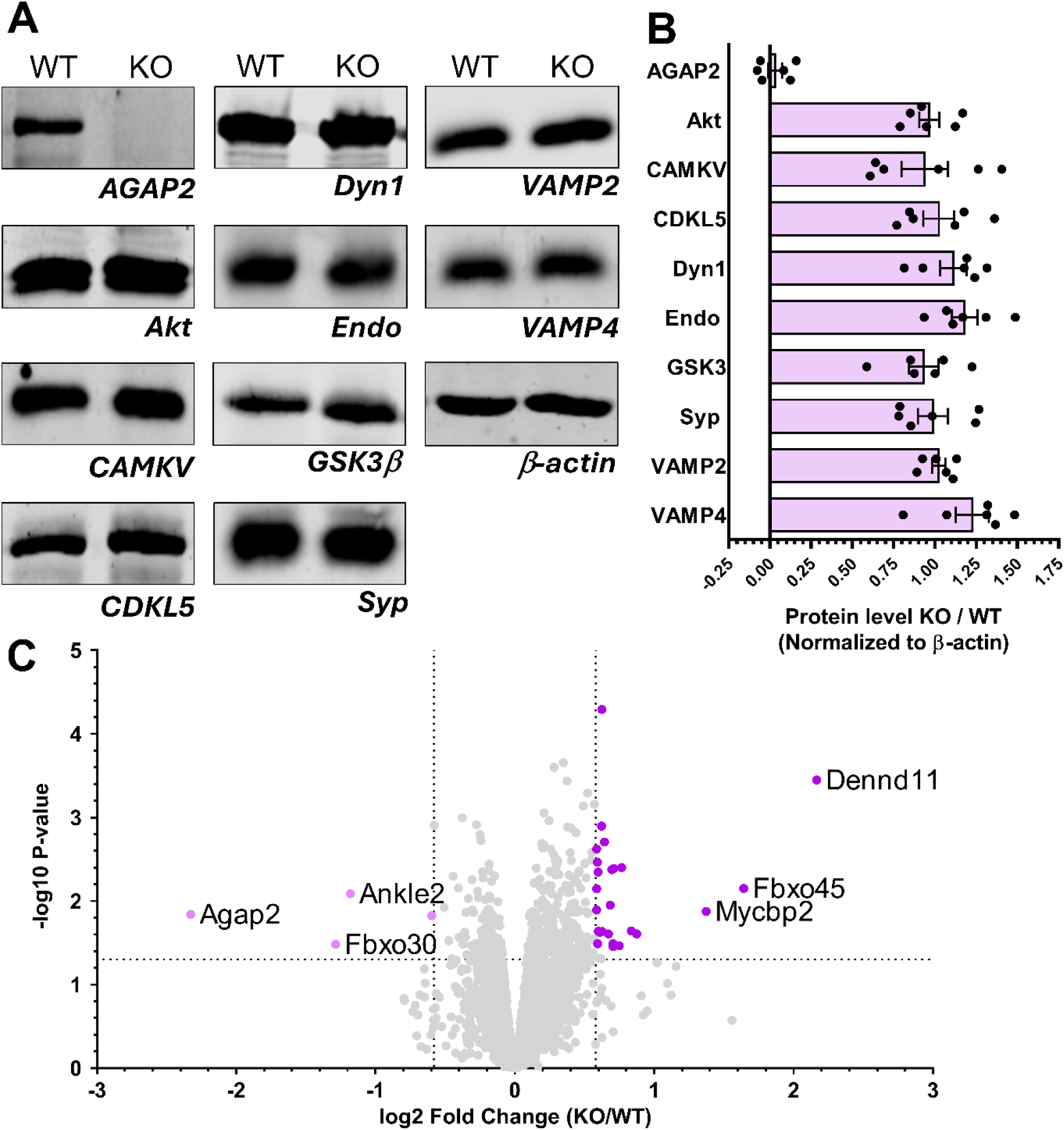
Agap2^-/-^ neurons display subtle changes in their presynaptic proteome. Synaptosomes (P2 fraction) were prepared from both *Agap2*^+/+^ (WT) and *Agap2*^-/-^ (KO) adult mice and then lysed. (**A**) Representative Western blots of WT and KO synaptosome lysates probed for the presence of AGAP2, Akt, GSK3β, calmodulin kinase-like vesicle-associated (CAMKV), cyclin-dependent kinase like 5 (CDKL5), dynamin-1 (Dyn1), endophilin-1 (Endo1), synaptophysin (Syp), VAMP2, VAMP4 and β-actin. (**B**) Quantification of band density in KO synaptosomes after normalisation to both β-actin and WT synaptosome levels ± SEM. (**C**) Synaptosomes (P2 fraction) from both WT and KO adult mice were subjected to label-free DIA mass spectrometry analysis. Volcano plot displays the log2 fold change in protein levels (KO/WT) from 7010 detected proteins with -log10 adjusted P-values on the Y-axis. Significantly decreased proteins are highlighted in lilac, significantly increased proteins highlighted in purple (proteins that displayed a significant change greater than 1 or -1 on the log2 scale are named).

To obtain a more global and unbiased determination of molecular changes within *Agap2*^-/-^ nerve terminals, we performed label-free data-independent acquisition (DIA) mass spectrometry analysis on synaptosomes derived from *Agap2*^-/-^ and *Agap2*^+/+^ littermates. This revealed no significant changes in protein expression when using a correction for multiple comparisons; however, AGAP2 levels were reduced by more than tenfold (Fig S2D, Table S1). A relaxation of the statistical stringency using a non-adjusted p value revealed that 3 proteins (F-box only protein 30, Ankyrin repeat and LEM domain-containing protein 2 and Vang-like protein 2) were significantly decreased in *Agap2*^-/-^ nerve terminals, whereas 27 proteins were significantly increased (Fig 2C, Supplementary Table 1). The largest fold increase was displayed by DENN domain-containing protein 11, with both F-box/SPRY domain-containing protein 1 and E3 ubiquitin-protein ligase MYCBP2 demonstrating the next largest change. However, the 30 significant changes out of over 7000 identified proteins were relatively subtle; therefore, loss of AGAP2 does not appear to overtly impact the presynaptic proteome.

### AGAP2 is required for optimal SV cargo retrieval only during intense activity

Since *Agap2* deletion did not result in dramatic changes in the presynaptic proteome, we next determined whether its absence impacted SV recycling, using the genetically encoded reporter synaptophysin-pHluorin (sypHy). The sypHy reporter consists of the abundant SV cargo synaptophysin with the pH-sensitive moiety, pHluorin, inserted into an intralumenal loop (Granseth *et al*, 2006). SypHy fluorescence is quenched in acidic environments such as the SV lumen, and unquenched at neutral pH, meaning that it reports SV fusion as an increase in fluorescence as it visits the cell surface, with subsequent cargo retrieval and SV acidification resulting in a fluorescence decrease (Kavalali & Jorgensen, 2014).

We first determined whether SV recycling was impacted during a stimulus train of 300 action potentials (10 Hz) in hippocampal cultures derived from *Agap2*^-/-^ and *Agap2*^+/+^ littermates (Fig 3A). *Agap2*^+/+^ neurons displayed a typical sypHy response, with an activity-dependent increase in fluorescence during stimulation, and a slower fluorescence decay post-stimulation (Fig 3B). *Agap2*^-/-^ neurons displayed an almost identical response to *Agap2*^+/+^ neurons, with the extent of evoked fluorescence not significantly different when normalised to the maximal sypHy response in the presence of alkaline buffer (which reveals the total SV pool, Fig 3C). Furthermore, the speed and extent of SV cargo retrieval post-stimulation was also not significantly altered when the remaining sypHy fluorescence was calculated 150 s after stimulation (Fig 3D). Finally, there was no obvious genotype-dependent alteration in the size of either the readily releasable or reserve SV pools, which was determined using stimuli that specifically mobilised these pools in the presence of the V-type ATPase inhibitor Bafilomycin A1 (to isolate SV fusion events, Fig 3E-G). Therefore, during typical trains of activity, *Agap2*^-/-^ neurons do not display dysfunctional SV exocytosis, SV cargo retrieval or SV pool sizes.

**Figure 3:**
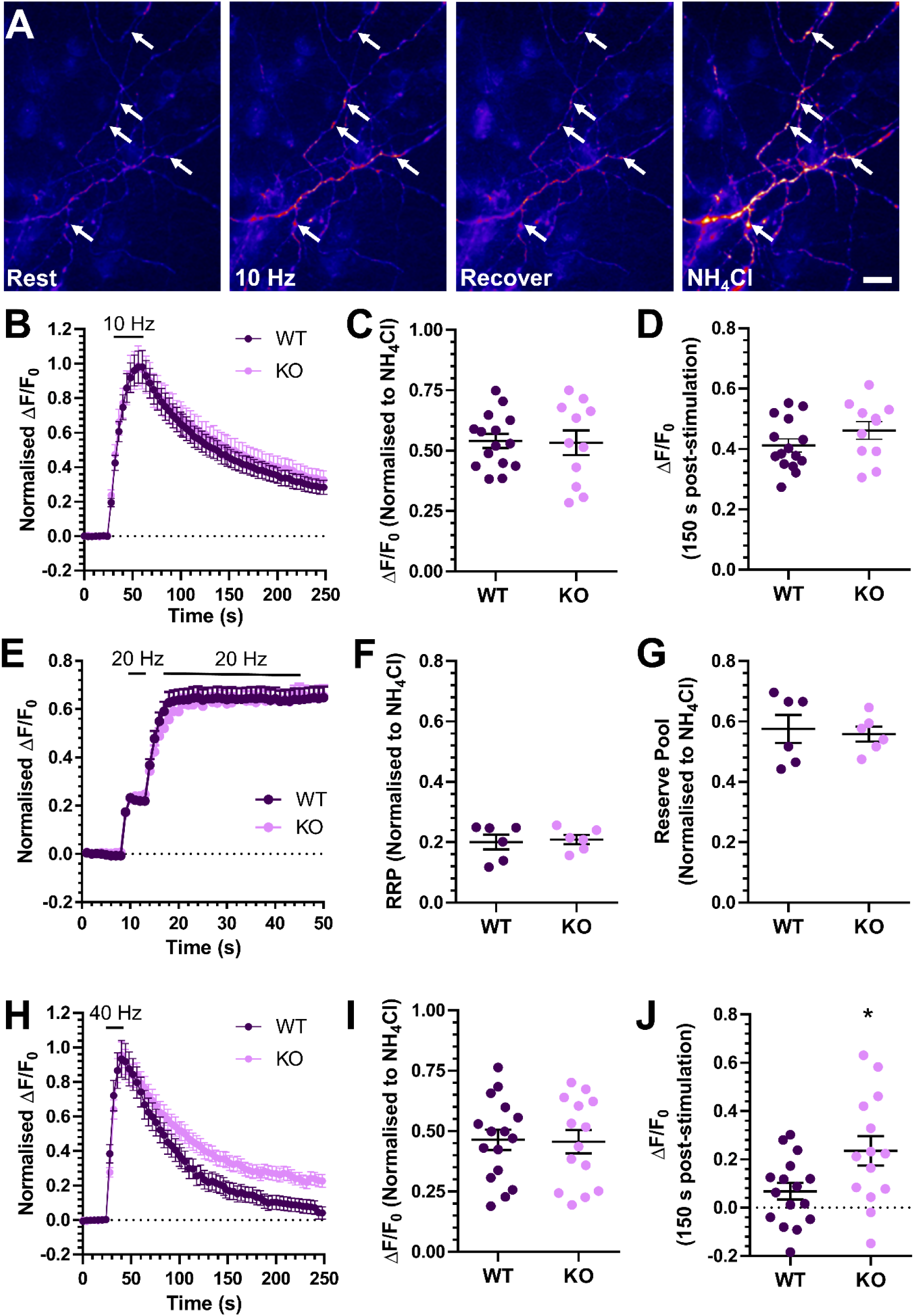
Agap2^-/-^ neurons display a deficit in SV cargo retrieval during intense activity. Primary hippocampal cultures of *Agap2*^+/+^ (WT) and *Agap2*^-/-^ (KO) neurons were transfected with sypHy at 7-10 DIV and used at 13-15 DIV. (**A**) Example responses from sypHy-expressing WT axons that were subjected to 300 action potentials at 10 Hz and perfused with NH_4_Cl solution 3 min after termination of stimulation. Representative images were selected display the sypHy response before (Rest), during (10 Hz) and 150 s after stimulation (Recover). The response to NH_4_Cl solution is also displayed. Arrows indicate responsive nerve terminals, scale bar, 2 μm. (**B-D, H-J**) SypHy-transfected WT and KO neurons were stimulated with either 300 action potentials at 10 Hz (**B-D**) or 400 action potentials at 40 Hz (**H-J**) with NH_4_Cl solution applied 3 min after termination of stimulation. (**B,H**) Mean sypHy fluorescence change in response to stimulation (ΔF/F_0_ ± SEM). Stimulation is indicated by bar. (**C,I**) Mean sypHy fluorescence at stimulation peak normalised to NH_4_Cl (ΔF/F_0_ ± SEM). (**D,J**) Mean sypHy fluorescence at 150 post-stimulation (ΔF/F_0_ ± SEM). (**E-G**) SypHy-transfected WT and KO neurons were stimulated with two consecutive trains of action potential stimuli (20 Hz, 2 s and 20 Hz 30 s) in the presence of 1 μM Bafilomycin A1 and then challenged with NH_4_Cl solution 3 min later. (**E**) Mean sypHy fluorescence change in response to stimulation (ΔF/F_0_ ± SEM). Stimulation is indicated by bar. (**F,G**) Mean sypHy fluorescence during the first (**F**, to mobilise the RRP) and second (**G**, to mobilise the reserve pool) normalised to NH_4_Cl (ΔF/F_0_ ± SEM). (**B-D**) WT n = 15, KO n = 11, (**E-G**) WT n = 6, KO n = 6, (**H-J**) WT n = 16, KO n = 14. (**C**) p=0.893, (**D**) p=0.177, (**F**) p=0.770, (**G**) p=0.847 (**I**) p=0.899, (**J**) p=0.020, two-sided t test.

The lack of impact of *Agap2* deletion on SV recycling suggests it does not perform a role in this process. However, previous studies had suggested a role in ADBE (Blumrich *et al*., 2023), an endocytosis mode that is only recruited during intense neuronal activity. To determine whether AGAP2 is specifically required during these conditions, we repeated our experiments using a high frequency action potential train (400 action potentials, 40 Hz) in sypHy-expressing neurons. When this stimulus paradigm was applied, *Agap2*^-/-^ neurons displayed a significant slowing in sypHy fluorescence decay post-stimulation compared to *Agap2*^+/+^ neurons, with no apparent impact on evoked peak height (Figure 3H-J), suggesting a frequency-dependent defect in SV cargo retrieval. This slowing was not due to inhibited SV acidification rates following endocytosis, since *Agap2*^-/-^ neurons displayed no significant difference to *Agap2*^+/+^ in response to pulses of impermeant acidic buffer (Fig S3). Under these conditions, impermeant acid buffer rapidly quenches the surface fraction of sypHy, allowing calculation of the rate of SV acidification in recently retrieved SVs (Granseth *et al*., 2006; Marland *et al*, 2016). Therefore, AGAP2 is required for optimal SV cargo retrieval, however only during intense neuronal activity.

### AGAP2 is essential for ADBE

The frequency-dependent perturbation of SV cargo retrieval in *Agap2*^-/-^ neurons suggested that AGAP2 may be required for optimal ADBE. To determine this, ADBE was monitored using the activity-dependent uptake of the large fluid-phase marker tetramethylrhodamine-dextran (TMR-dextran), which selectively labels this endocytosis mode due to steric hinderance (Clayton & Cousin, 2009). TMR-dextran (50 μM) was applied to either *Agap2*^-/-^ or *Agap2*^+/+^ neurons during a high frequency stimulus train (400 action potentials, 40 Hz) and then immediately washed away (Fig 4A, 4B). Quantification of the number of TMR-dextran positive nerve terminals in *Agap2*^-/-^ neurons revealed a large reduction compared to *Agap2*^+/+^ controls (25.3 ± 8.4 % of *Agap2*^+/+^, Fig 3C), suggesting an essential role for AGAP2 in ADBE. This reduction was not due to fewer nerve terminals in *Agap2*^-/-^ cultures, since immunofluorescence labelling for the SV cargo SV2A revealed no significant genotype-dependent difference (Fig 4D).

**Figure 4:**
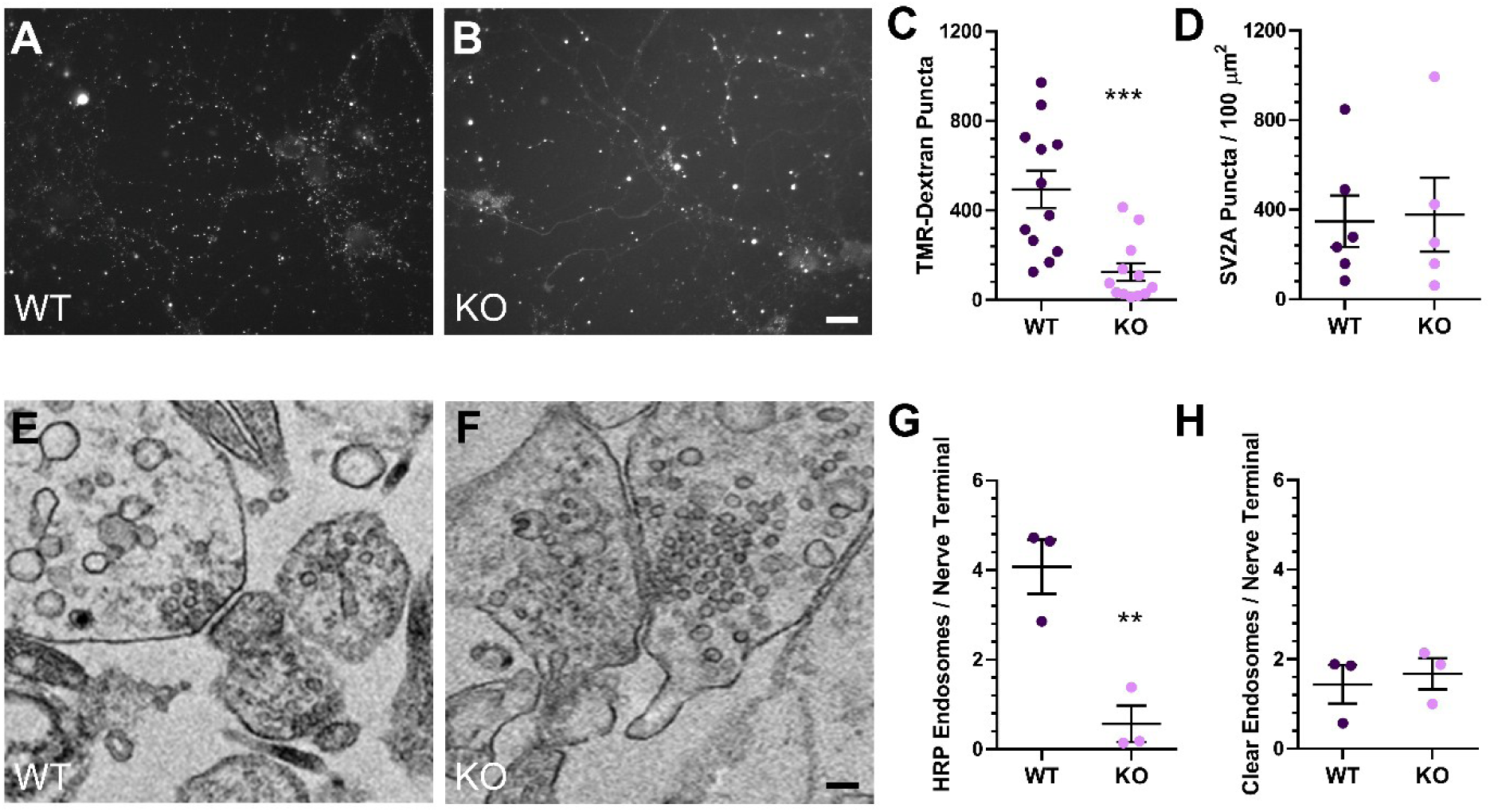
Agap2^-/-^ neurons display a profound deficit in ADBE. (**A-C**) Primary hippocampal cultures of *Agap2*^+/+^ (WT) and *Agap2*^-/-^ (KO) at 13-15 DIV were stimulated with a train of 400 action potentials (40 Hz) in the presence of 50 μM TMR-dextran. TMR-dextran was washed away immediately after stimulation. (**A,B**) Representative images of TMR-dextran uptake from WT (**A**) and KO (**B**) neurons are displayed. Scale bar indicates 15 μm. (**C**) Quantification of the number of TMR-dextran puncta ± SEM (WT n=12, KO n=12, two-tailed t test, p = 0.0006). (**D**) WT and KO primary hippocampal neuronal cultures were fixed and stained for the presence of SV2A. The mean number of SV2A puncta per field of view is displayed ± SEM (WT n=6, KO n=5, two-tailed t test, p = 0.882). (**E-H**) WT and KO primary hippocampal neuronal cultures were challenged with a train of 400 action potentials (40 Hz) in the presence of 10 mg/ml horse radish peroxidase (HRP). All cultures were fixed immediately after stimulation. (**E,F**) Representative images of HRP-labelled nerve terminals from either WT (**E**) or KO (**F**) cultures. Arrows indicate examples of HRP-labelled endosomes. Scale bar 150 nm. (**G,H**) Quantification of the number of HRP-labelled (**G**) and clear (**H**) endosomes ± SEM (WT n=3, KO n=3, two-tailed t test, **G** p = 0.009, **H** p=0.693).

To confirm the essential requirement for AGAP2 in ADBE, we analysed the number of bulk endosomes generated via this endocytosis mode using electron microscopy and a distinct fluid-phase marker; horseradish peroxidase (HRP). The protocol was identical to that performed with TMR-dextran, with HRP (10 mg/ml) co-applied to either *Agap2*^-/-^ or *Agap2*^+/+^ neurons during a high frequency stimulus train (400 action potentials, 40 Hz, Fig 4E, 4F). Subsequent conversion of HRP to an electron dense product revealed the number of HRP-labelled endosomes and SVs generated via ADBE and other endocytosis modes. *Agap2*^+/+^ neurons displayed a robust formation of HRP endosomes, whereas the number of HRP endosomes in *Agap2*^-/-^ neurons were markedly reduced (13.9 ± 5.2 % of *Agap2*^+/+^, Fig 4G). In contrast, the number of unlabelled endosomes (Fig 4H), HRP endosome diameter (Fig S4A) and clear (Fig S4B) or HRP SV number (Fig S4C) was unaffected by genotype. Therefore, using both optical and morphological analysis, AGAP2 is an essential molecule for ADBE.

### AGAP2-L is the dominant AGAP2 isoform required for ADBE

The *Agap2* gene generates three isoforms, AGAP2-S, AGAP2-A and AGAP2-L, all of which have shared and unique domains (Ahn *et al*., 2004b; Rong *et al*., 2003; Ye *et al*., 2000). Therefore, we next determined which isoform(s) were required for control of ADBE. AGAP2-S was discounted from this analysis, since it is exclusively expressed in the nucleus (Ye *et al*., 2000). To determine the requirement for either or both AGAP2-A and AGAP2-L in ADBE, we performed molecular replacement studies in *Agap2*^+/+^ or *Agap2*^-/-^ neurons expressing mCerulean-tagged versions of these isoforms (mCer-AGAP2-A, mCer-AGAP2-L, Fig 5A). ADBE was assessed via activity-dependent (400 action potentials, 40 Hz) uptake of TMR-dextran, with the number of TMR-dextran positive nerve terminals in transfected neurons quantified (Fig 5B).

**Figure 5:**
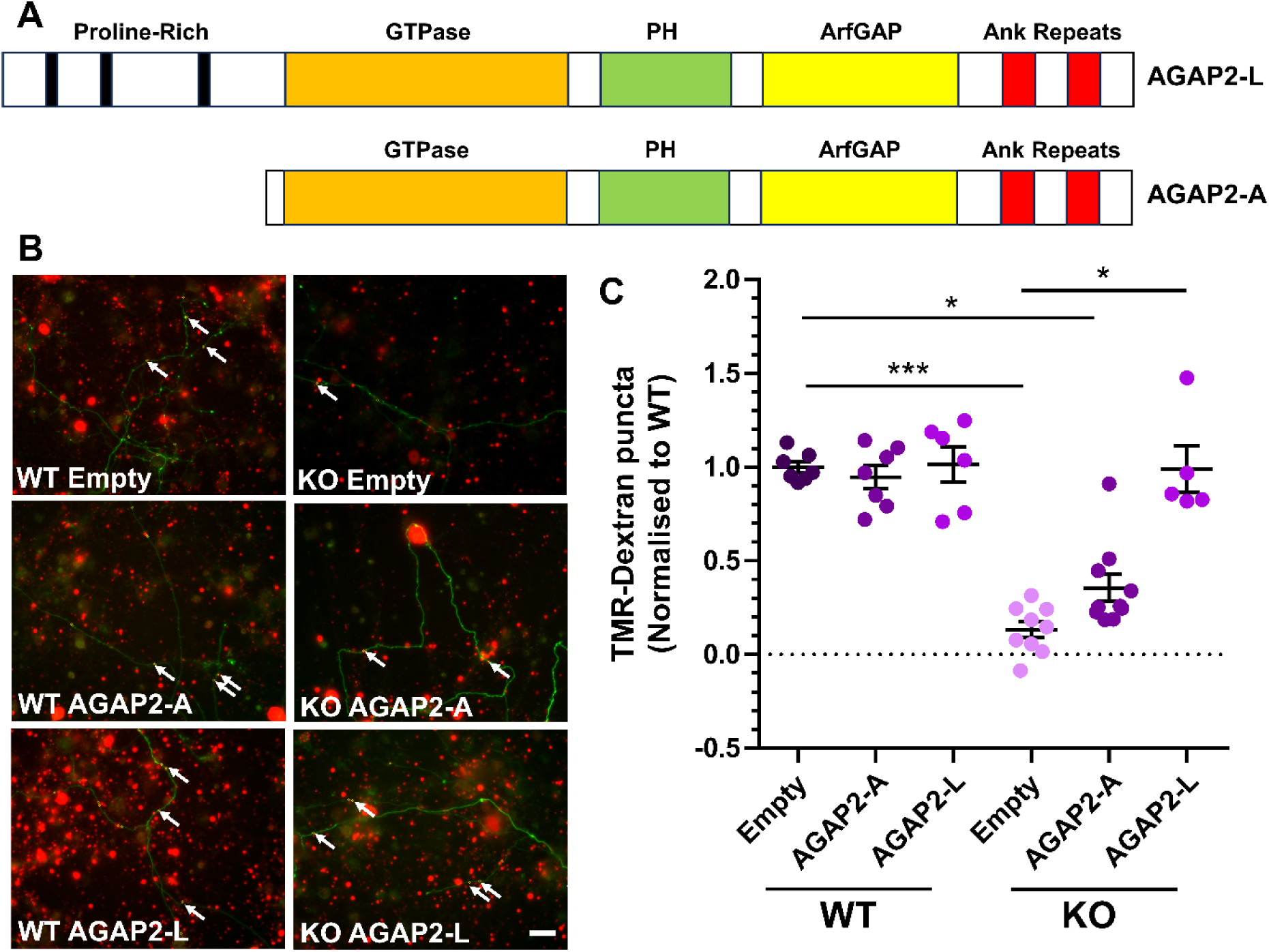
AGAP2-L is essential for ADBE. (**A**) Representative domain structure of both AGAP2-L and AGAP2-A. (**B,C**) Primary hippocampal cultures of *Agap2*^+/+^ (WT) and *Agap2*^-/-^ (KO) neurons were transfected with either mCerulean (mCer)-tagged AGAP2-A, AGAP2-L or an empty mCer vector control at DIV 7-10. At DIV 13-15 neurons were stimulated with a train of 400 action potentials (40 Hz) in the presence of 50 μM TMR-dextran. TMR-dextran was washed out immediately after stimulation. (**B**) Representative overlay images of TMR-dextran uptake (Red) in WT and KO neurons expressing mCer plasmids (Green) are displayed. Arrows indicate nerve terminals that have accumulated TMR-dextran. Scale bar indicates 15 μm. (**C**) Quantification of the number of TMR-dextran puncta normalised to WT empty vector ± SEM (WT Empty n=7, WT mCer-AGAP2-A n=7, WT mCer-AGAP2-L n=6, KO Empty n=9, KO mCer-AGAP2-A n=10, KO mCer-AGAP2-L n=5, Kruskal-Wallis test: Compared to WT Empty, all p>0.999 except KO Empty p=0.0004, KO mCer-AGAP2-A p=0.0262; Compared to KO Empty, KO mCer-AGAP2-L p=0.0246).

A robust reduction in TMR-dextran positive puncta was observed in *Agap2*^-/-^ neurons expressing the mCerulean empty vector, in comparison to *Agap2*^+/+^ neurons (13.1 ± 3.7 % of *Agap2*^+/+^), confirming the essential requirement for AGAP2 in ADBE (Fig 5C). Expression of either mCer-AGAP2-A or mCer-AGAP2-L did not impact the amount of TMR-dextran positive nerve terminals in *Agap2*^+/+^ neurons, indicating no dominant negative effect of their expression on ADBE (Fig 5C). A modest increase in the number of TMR-dextran puncta was observed in *Agap2*^-/-^ neurons expressing mCer-AGAP2-A (35.1 ± 6.4 %), whereas those expressing mCer-AGAP2-L displayed a full rescue of function equivalent to *Agap2*^+/+^ controls (100.4 ± 9.1 %, Fig 5C). Therefore, AGAP2-L is the isoform of AGAP2 required for ADBE.

### The PRD and GTPase domain of AGAP2-L are essential for ADBE

The major distinction between AGAP2-A and AGAP2-L is the N-terminal PRD within the latter (Rong *et al*., 2003), suggesting this domain is critical for the role of AGAP2-L in ADBE. To determine this, we next assessed the impact of disrupting its function via either established structural (P187L) or disease-associated (P301A) mutations (Iossifov *et al*., 2014; Rong *et al*., 2003) (Fig 6A). *Agap2*^-/-^ neurons were transfected with either wild-type AGAP2-L (mCer-AGAP2-L_WT_) or PRD mutants (mCer-AGAP2-L_P187L_, mCer-AGAP2-L_P301A_) with ADBE assessed via TMR-dextran uptake during a high frequency stimulus train (400 action potentials, 40 Hz, Fig 6B). *Agap2*^-/-^ neurons expressing mCer-AGAP2-L_WT_ exhibited robust TMR-dextran uptake as observed previously (Fig 5C). However, *Agap2*^-/-^ neurons expressing either PRD mutant displayed a greatly reduced number of TMR-dextran positive nerve terminals (mCer-AGAP2-L_P187L_ 28.4 ± 5.8 %; mCer-AGAP2-L_P301A_ 27.3 ± 4.2 %, Fig 6C). Therefore, the PRD of AGAP2-L appears to be essential for its function in ADBE.

**Figure 6:**
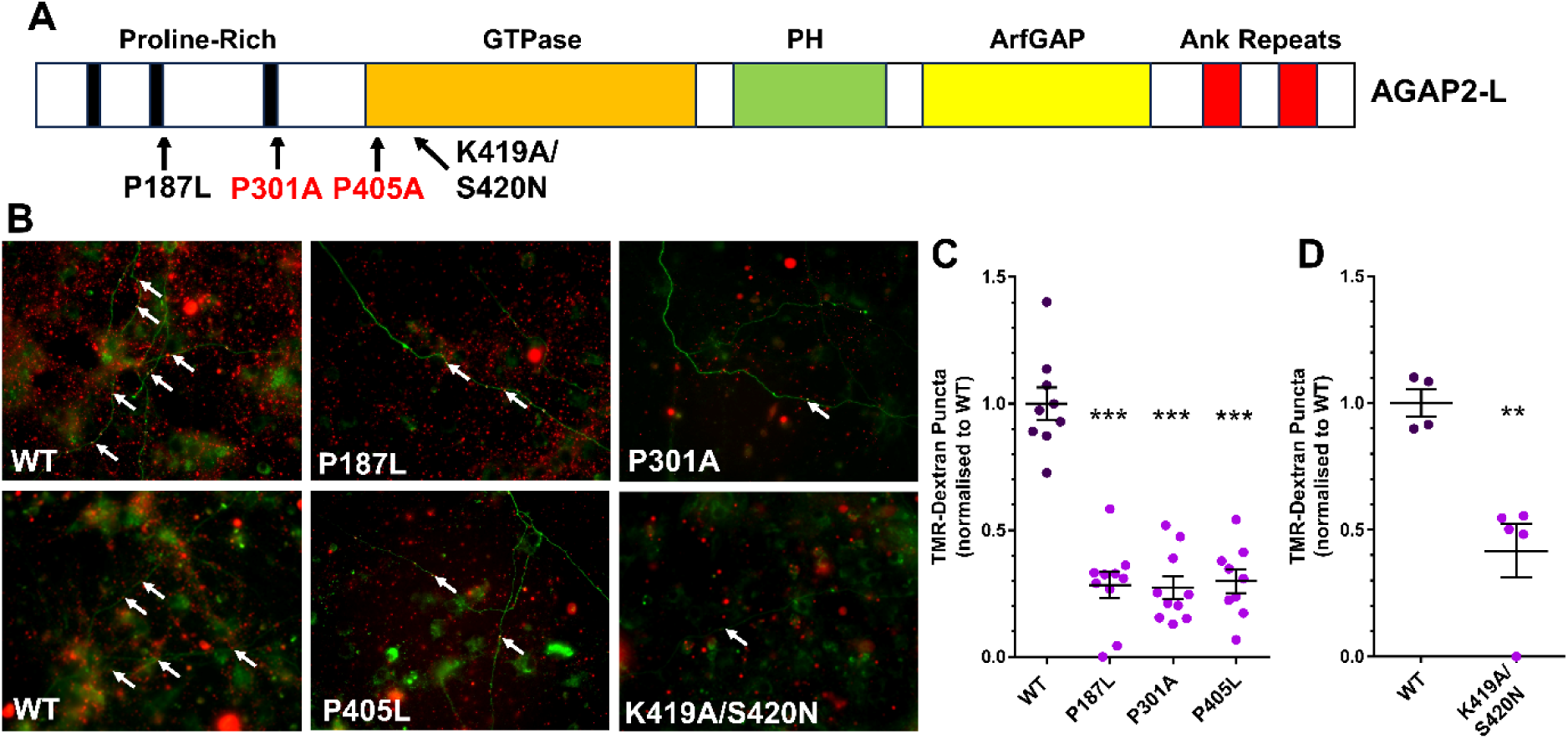
The PRD and GTPase domains of AGAP2-L are required for ADBE. (**A**) Diagram illustrating the position of mutations P187L, P301A, P405L, K419A/S420N within the AGAP2-L PRD and GTPase domains. Structural mutants are represented as black, with patient mutations as red. (**B-D**) Primary hippocampal cultures of *Agap2*^-/-^ (KO) neurons were transfected with either wild-type (WT) mCerulean (mCer)-tagged AGAP2-L or mCer-AGAP2-L with the mutations P187L, P301A, P405L, K419A/S420N at DIV 7-10. At DIV 13-15 neurons were stimulated with a train of 400 action potentials (40 Hz) in the presence of 50 μM TMR-dextran. TMR-dextran was washed out immediately after stimulation. (**B**) Representative Overlay images of TMR-dextran uptake (Red) in KO neurons expressing mCer plasmids (Green) are displayed. Arrows indicate nerve terminals that have accumulated TMR-dextran. Scale bar indicates 15 μm. (**C,D**) Quantification of the number of TMR-dextran puncta normalised to WT empty vector ± SEM (WT n=9, P187L n=10, P301A n=10, P405L n=9, K419A/S420N n=5, **C,** Compared to WT, P187L p<0.0001, P301A p<0.0001, P405L p<0.0001, one-way ANOVA; **D,** Compared to WT, K419A/S420N p=0.0027, Unpaired t test).

The core GTPase domain of all AGAP2 isoforms is critical to regulate their effector function (Ahn & Ye, 2005). Therefore, we next determined whether this activity was also required for AGAP2-L function in ADBE. We took a similar approach to the determination of PRD function, where we examined the ability of both structural and disease-associated mutations to restore TMR-dextran uptake in *Agap2*^-/-^ neurons. Here, we exploited the patient mutation P405L (Iossifov *et al*., 2014), and an established GTP binding deficient mutant K419A/S420N (Ye *et al*., 2000) (Fig 6A). *Agap2*^-/-^ neurons expressing either mCer-AGAP2-L_P405L_ or mCer-AGAP2-L_K419A/S420N_ displayed a significant failure to rescue activity-dependent TMR-dextran uptake to the level of those expressing mCer-AGAP2-L_WT_ (mCer-AGAP2-L_P405L_ 29.9 ± 4.3 %; mCer-AGAP2-L_K419A/S420N_ 41.3 ± 7.3 %, Fig 6B-D). This suggests that GTP-bound AGAP2-L is required for ADBE, potentially as an effector of protein interactions.

## Discussion

ADBE is the dominant form of endocytosis at the presynapse both *in vitro* and *in vivo* during intense neuronal activity (Clayton et al., 2008; Körber et al., 2012). The molecular mechanism for this retrieval mode is still emerging, however one key molecular player is GSK3, whose kinase activity is essential for maintenance of ADBE (Clayton *et al*., 2010). PI4KIIα is another essential ADBE molecule, with a number of its interactions, including that with AGAP2, regulated by GSK3-dependent phosphorylation (Blumrich *et al*., 2023). In this study, we exploited the *Agap2*^-/-^ mouse to reveal an obligatory role for AGAP2 in ADBE. The AGAP2-L isoform was required for this role, with essential functions for both its PRD and GTPase domains.

ADBE is an essential presynaptic mechanism that replenishes the recycling SV pool during intense neuronal activity (Cheung *et al*, 2010). Importantly, its inhibition via a series of molecular interventions limits presynaptic performance during multiple trains of neuronal activity (Blumrich *et al*., 2023; Bonnycastle *et al*, 2022; Nicholson-Fish *et al*, 2015). Dysfunctional ADBE in *Agap2*^-/-^ neurons was suggested by a selective deficit in SV cargo retrieval only during intense neuronal activity. The essential requirement for AGAP2-L was confirmed using both optical and morphological analysis of large fluid phase marker uptake in *Agap2*^-/-^ nerve terminals. An essential role for AGAP2 in ADBE is corroborated by previous studies in *Drosophila.* In flies where the AGAP2 orthologue CenG1A was deleted from presynaptic neurons, nerve terminals displayed a greatly reduced number of endosomal structures in comparison to controls, in agreement with an inhibition of ADBE (Homma *et al*, 2014).

We hypothesised that AGAP2-A could perform a central role in ADBE, since it is essential for the rapid cell surface recycling of membrane cargo via the endolysosomal system (Nie *et al*., 2005). This function is mediated via PH-dependent interactions with the adaptor protein complex AP1 (which is essential for ADBE (Cheung & Cousin, 2012; Ivanova *et al*., 2021)). In this context, AP1 binding inhibits AGAP2-A GAP activity, biasing it towards a GTP-loaded state. This is important for its trafficking function, since AP1 is mislocalised from the TGN in non-neuronal cells overexpressing WT AGAP2-A, but not mutant with deficient GAP activity (Nie *et al*., 2005). Furthermore, the AGAP2-A PH domain is also required for β2-adrenergic receptor trafficking, via interactions with β-arrestins (Wu *et al*., 2013). However, when examined, AGAP2-A only partially rescued ADBE in *Agap2*^-/-^ neurons. Therefore, while AGAP2-A may partially substitute in ADBE, our experiments strongly suggest AGAP2-L is the dominant isoform in this process.

What is the mechanism of AGAP2-L in ADBE? The major distinction between AGAP2-A and AGAP2-L is latter’s N-terminal PRD domain, suggesting interactions via this domain are critical for its role. This domain has a series of canonical and non-canonical proline-rich motifs (PRMs) and two discrete proline mutants (P187L, P301A) failed to restore TMR-dextran uptake in *Agap2*^-/-^ neurons. Clues to a potential mechanism come from AGAP2-S (which has an identical PRD (Ye *et al*., 2000)). Here, the cytoskeletal scaffolding molecule, protein 4.1N, binds at a PRM at the extreme N-terminus of the PRD (Ye *et al*., 2000). This protein links membrane proteins to the actin-spectrin cytoskeleton (Yang *et al*, 2021), and potentially could recruit AGAP2-L to sites of endocytosis. Furthermore, phospholipase-Cγ binds to distinct PRMs within the PRD via its SH3 domain, and in doing so acts as an AGAP2-S GEF (Ye *et al*., 2002). This is important, since the GTP bound status of AGAP2-S is essential to activate PI3-kinase, with a dominant negative GTP-binding mutant identical to the one used in this study unable to activate the enzyme (Ye *et al*., 2000). Intriguingly, the P301A mutation falls within the binding region of the phospholipase-Cγ, suggesting a similar presynaptic SH3 domain interaction may be required. A number of essential molecules for endocytosis (and indeed ADBE) contain SH3 domains (Clayton *et al*., 2009; Gad *et al*, 2000; Imoto *et al*., 2022; Pechstein *et al*, 2015; Shupliakov *et al*, 1997; Watanabe *et al*, 2018) and it is a matter of urgency to determine which, if any, bind the AGAP2-L N-terminus to control both its subcellular localisation and potentially its intrinsic GTPase activity in a similar manner to phospholipase-Cγ.

The P187A mutation also failed to restore ADBE in *Agap2*^-/-^ neurons. This mutant lies within a PRM required for recruitment of AGAP2-L to the post-synaptic density via interactions with the protein Homer-1. This recruitment occurs during activation of group 1 metabotropic glutamate receptors, resulting in the downstream activation of cytosolic PI3-kinase (Rong *et al*., 2003). AGAP2-L also interacts with the protein merlin using the same Homer-1-binding PRM (Rong *et al*., 2004). Similar to AGAP2-S PRD interactions, the GTP loading status of AGAP2-L also dictated these interactions, with a GTP-binding mutant significantly reducing both merlin and PI3-kinase binding (Rong *et al*., 2003; Rong *et al*., 2004). Therefore, a potential mechanism for AGAP2-L in ADBE is via a GTP-regulated PRD-mediated interaction with a presynaptic protein via its PRD. However, a GDP-regulated interaction should not be discounted, since phospholipase-Cγ selectively interacts with the GDP-loaded form of AGAP2-S, commensurate with its role of a GEF (Ye *et al*., 2002). The failure of an AGAP2-L mutant with disrupted GTP binding (K419A/S420N) to restore ADBE in *Agap2*^-/-^ neurons does not discount this scenario, since this mutant acts in a dominant negative manner (Ye & Snyder, 2004).

A related potential parallel mechanism for AGAP2-L control of ADBE is a direct GTPase domain interaction with a target presynaptic protein. For example, the AGAP2-L GTPase domain binds the protein UNC5B, which typically triggers apoptosis in the absence of its netrin ligand. In this system, netrin triggers the AGAP2-L-UNC5B interaction in heterologous expression systems, but not with a GTP binding mutant (Tang *et al*., 2008). Again, PI3-kinase activity is triggered by this cascade, with disruption of this complex resulting in failure to stimulate this lipid kinase (Tang *et al*., 2008). In a parallel process, the AGAP2-L GTPase domain directly interacts with glutamate receptor-interacting protein-1 (GRIP-1), which is essential for postsynaptic AMPA receptor (GluA2) trafficking (Chan *et al*., 2011). AGAP2-L is proposed to be instrumental in amplifying PI3-kinase activity to facilitate trafficking of AGAP2-L/GRIP-1/GluA2 complexes to the postsynaptic surface. Therefore, a parallel direct association of a presynaptic molecule with the GTPase domain of AGAP2-L provides a complementary model for its function in ADBE. This is pertinent, since activity-dependent activation of PI3-kinase is essential for ADBE (Nicholson-Fish *et al*, 2016; Smillie & Cousin, 2012), providing either a potential recruitment mechanism for AGAP2-L to endocytic sites via PI(3,4,5)P_3_ binding, or a more direct involvement in activating this lipid kinase via PI(3,4,5)P_3_ activation of AGAP2-L GTPase activity (Hu *et al*, 2005).

Disease-associated AGAP2-L mutants failed to rescue TMR-dextran uptake in *Agap2*^-/-^ neurons, suggesting dysfunctional ADBE may underlie some of the symptoms observed in these individuals. In support, ADBE is dysfunctional in six independent rodent models of Autism Spectrum Disorder (Bonnycastle *et al*., 2022; Bonnycastle *et al*, 2025), suggesting that this endocytosis mode is a potential convergence point for neurodevelopmental disorders. Future work will determine whether reduced ADBE contributes directly to these disorders, or instead is a compensatory mechanism in response to the neuronal and circuit hyperexcitability observed in these conditions.

In conclusion, we reveal that AGAP2-L is an essential checkpoint in ADBE. We predict that its molecular action may either be as an adaptor molecule, recruiting presynaptic proteins via its N-terminal PRD to control ADBE, or it may function as a direct effector, with these same interactions increasing GTP-loaded AGAP2-L to drive PI3-kinase activity essential for ADBE.

## Acknowledgements

We thank Dr. Christiana Kontaxi for preparation of rat subcellular fractionation samples. JP was supported by a studentship from the Simons Initiative for the Developing Brain, funded by an award from the Simons Foundation Autism Research Initiative (529508). This work was supported by funding for the Wellcome Discovery Research Platform for Hidden Cell Biology (226791) and we gratefully acknowledge support from the Structural Biology core, specifically Fernanda Cisneros Soberanis. For the purpose of open access, the author has applied a CC-BY public copyright license to any author accepted manuscript version arising from this submission.

## Author Contributions

Conceptualization, MAC; Methodology, JP, AF, MT, MAC; Formal Analysis, JP, AF; Investigation, JP, AF, MT, MAC; Resources, NK, MT; Writing – Original Draft, JP, MAC; Writing – Review & Editing, all authors; Funding Acquisition, JP, MT.

## Methods

### Reagents and tools table

| REAGENT or RESOURCE | SOURCE | IDENTIFIER |
|---|---|---|
| **Antibodies** |  |  |
| AGAP2 | NovusBio | Cat # NBP2-24498 |
| AKT | Cell Signaling | Cat # 9272S |
| B-actin (HRP–coupled) | Sigma Aldrich | Cat # A3854 |
| CAMKV | Abcam | Cat # Ab69564 |
| CDKL5 | R & D Systems | Cat # AF6948 |
| Dynamin-1 | ProteinTech | Cat # 18205-1-AP |
| Endophilin | Abcam | Cat # Ab169762 |
| EGFP | Abcam | Cat # ab13970 |
| GSK3-α | Cell Signaling | Cat # 4818T |
| PSD95 | Neuromab | Cat # 75-028 |
| Synaptophysin | Synaptic Systems | Cat # 101-002 |
| SV2A | Abcam | Cat # ab32942 |
| VAMP2 | Abcam | Cat # Ab3347 |
| VAMP4 | Synaptic Systems | Cat # 136 002 |
| vGLUT1 | Synaptic Systems | Cat # 135304 |
| Anti – Goat IR Dye CW800 | Li – Cor | Cat # 925-32214 |
| Anti – Rabbit IR Dye CW800 | Li – Cor | Cat # 925-32213 |
| Anti – Mouse IR Dye CW800 | Li – Cor | Cat # 925-32212 |
| Anti – Goat IR Dye CW680 | Li – Cor | Cat # 925-68074 |
| Anti -Rabbit IR Dye CW680 | Li – Cor | Cat # 925-68073 |
| **Chemicals** |  |  |
| Vectastain ABC kit | Vector Laboratories, USA | Cat # PK-4000 |
| Acetic Acid | Scientific laboratory supplies Ltd. | Cat # CHE1012 |
| Acetonitrile | Fisher Scientific | Cat # A955-212 |
| Sodium acetate | Sigma Aldrich, UK | Cat # 127-09-3 |
| DL-2-Amino-5-phosphonopentamoic acid (AP5) | Abcam | Cat # ab120044 |
| Bafilomycin A1 | Cayman Chemical Company, USA | Cat # 11038 |
| Bicinchoninic acid protein assay (BCA, buffers B and A, and albumin standard) | ThermoFisher Scientific, Fisher Scientific | Cat #s 23222, 23223, BP9702 |
| Boric Acid | Sigma Aldrich, UK | Cat # B6768 |
| Bovine serum albumin | Roche Diagnostics GmbH, Germany | Cat # 10735078001 |
| β-mercaptoethanol | Sigma Aldrich, UK | Cat # M3250 |
| Bromophenol blue | Sigma Aldrich, UK | Cat # B0126 |
| B-27™ Supplement (50X), serum free | Invitrogen/Life Technologies | Cat # 17504044 |
| cOmplete EDTA- free protease inhibitor | Sigma Aldrich, UK | Cat # 4693132001 |
| 6-cyano-7-nitroquinoxaloine-2,3-dione (CNQX) | Abcam | Cat # ab120271 |
| Cytosine arabinofuranoside (AraC) | Sigma Aldrich, UK | Cat # C1768 |
| D-(+)-Glucose | Sigma Aldrich, UK | Cat # G5767 |
| DNAse | Sigma Aldrich, UK | Cat # D5025 |
| Dimethyl sulfoxide | Sigma Aldrich, UK | Cat # D8418 |
| DPX mountant | VWR | Cat # 360292F |
| Durcupan resin | Sigma Aldrich, UK | Cat # 44610 |
| EDTA | Sigma Aldrich, UK | Cat # E5134 |
| EGTA | Sigma Aldrich, UK | Cat # E4378 |
| Expand Long Template PCR system | Roche | Cat # 11681842001 |
| DMEM | Thermo-Fischer Scientific, UK | Cat # 41966 |
| DMEM F12 | Thermo-Fischer Scientific, UK | Cat # 21331-020 |
| Evotips | Evosep | Cat # EV2011 |
| FluorSave Reagent | Millipore, Darmstadt, Germany | Cat # 345789 |
| Foetal Bovine serum (FBS) | BioSera, France | Cat # S1810-500 |
| Formic acid | Sigma-Aldrich, UK | Cat # 84865 |
| Glucose | Sigma Aldrich, UK | Cat # G5767 |
| Glutaraldehyde | Agar Scientific, Stanstead, UK | Cat# AGR1020 |
| HEPES | Fisher Bioreagents, UK | Cat # BP3101 |
| Horse Radish Peroxidase | Merck Life Science, UK | Cat # P8250 |
| HPLC water | Fisher Scientific | Cat # W/0112/17 |
| Iodoacetamide | Sigma-Aldrich | Cat # I1149 |
| Lead citrate | Sigma Aldrich, UK | Cat # 1073980100 |
| L-glutamine | Gibco, UK | Cat # 25030-024 |
| Lipofectamine 2000 | ThermoFisher Scientific, UK | Cat # 11668027 |
| MES hydrate | Sigma Aldrich, UK | Cat # M8250 |
| Methanol | Fisher Sci | Cat # A456-212 |
| Neurobasal<sup>TM</sup> Medium | Invitrogen/Life Technologies | Cat # 21103049 |
| NaCl | Sigma Aldrich, UK | Cat # S7636 |
| Na<sub>2</sub>HPO<sub>4</sub> | Acros Organic, UK | Cat # 448140010 |
| NaH<sub>2</sub>PO<sub>4</sub> | Acros Organic, UK | Cat # 447760010 |
| Nissl (Cresyl Violet) | Sigma Aldrich, UK | Cat # C5042 |
| Nitrocellulose membrane | Amersham Biosciences, UK | Cat # 10600002, |
| Odyssey Intercept-PBS buffer | Licor Biosciences, USA | Cat # 927-70001 |
| Osmium tetroxide | Agar Scientific, UK | Cat # R1024 |
| Papain | Worthington Biochemical | Cat # LK003178 |
| Paraformaldehyde | Agar Scientific, Stanstead, UK | Cat # AGR1026 |
| Penicillin/streptomycin | Gibco, UK | Cat # 15140-122 |
| Poly-D-lysine | Sigma Aldrich, UK | Cat # P7886 |
| Polypropylene oxide | Thermo Fisher Scientific, UK | Cat # 430868000 |
| Ponceau S | Sigma Aldrich, UK | Cat # P7170 |
| Protease inhibitor mix | Sigma Aldrich, UK | Cat # P8849 |
| Resin | TAAB, UK | Cat # T031 |
| SIGMAFAST 3,3'-diaminobenzidine | Sigma-Aldrich, UK | Cat # D4293 |
| Sodium Cacodylate | Clinisciences Ltd | Cat # 41920134-3 |
| Sodium Dodecyl Sulphate | Fisher Sci | Cat # BP8200 |
| S-trap Micro | Protifi | Cat # C002-MICRO-0080PK |
| Sucrose | Sigma Aldrich, UK | Cat # S5016 |
| Tetramethylrhodamine (TMR) dextran, 40,000 MW | Life Technologies, UK | Cat # D1842 |
| Triethyl Ammonium Bicarbonate (TEAB) | Sigma-Aldrich | Cat # T7408 |
| Tris(2-carboxyethyl)phosphine | Sigma-Aldrich | Cat # 646547 |
| Trypan blue | Merck Life Science, UK | Cat # T8154 |
| Trypsin | Worthington, UK | Cat # LS003740 |
| Tween-20 | Sigma Aldrich, UK | Cat # P1375 |
| Triton X-100 | Sigma Aldrich, UK | Cat # T8787 |
| Uranyl acetate | Agar Scientific, Stanstead, UK | Cat # AGR1000 |
| **Experimental Models: organisms/strains** |  |  |
| Sprague Dawley Rat | Charles River, UK | N/A |
| C57BL/6J mice | Charles River, UK | N/A |
| *Agap2* (tm1.1Nhk) | This paper | N/A |
| **Recombinant DNA** |  |  |
| Syp-pH | Prof. Leon Lagnado (University of Sussex (Granseth *et al.*, 2006)) | RRID: Addgene_24478 |
| mCerulean-C1 | (Clayton *et al.*, 2010) | N/A |
| mCer-AGAP2-A | VectorBuilder | VB230724-1324hkk |
| mCer-AGAP2-L | VectorBuilder | VB230410-1071gfu |
| mCer-AGAP2-L P187L | This paper | N/A |
| mCer-AGAP2-L P301A | This paper | N/A |
| mCer-AGAP2-L P405L | This paper | N/A |
| mCer-AGAP2-L K419A/S420N | This paper | N/A |
| **Software and Algorithms** |  |  |
| Fiji | http://fiji.sc | RRID:SCR_002285 |
| GraphPad Prism 11.0.1 | https://www.graphpad.com | RRID:SCR_002798 |

### Animals

All procedures were performed in accordance with the UK Animal (Scientific Procedures) Act 1986, under Project and Personal licence authority and were approved by the Animal Welfare and Ethical Review Body at the University of Edinburgh (Home Office Project Licence - PP5745138 and PP6320781). All animals were killed by schedule 1 procedures in accordance with UK Home Office Guidelines. Specifically, pregnant adult (older than 2 months) females were killed by exposure to rising CO_2_ followed by decapitation to confirm death. Embryos were killed by decapitation followed by destruction of the brain. Adult mice or rats for synaptosomes or subcellular fractionation were culled via cervical dislocation followed by decapitation to confirm death. All mouse colonies were housed in standard open top caging on a 14 h light/dark cycle (light exposure between 07:00-21:00). Breeders were fed RM1 chow, whereas stock mice were maintained on RM3 chow. All mice had free access to water. The ambient temperature ranged between 19 – 23°C with humidity 55 ± 10%. Wild-type C57BL/6J mice and Sprague-Dawley rats were sourced from an in-house colony at the University of Edinburgh (original source – Charles River Laboratories, UK).

### Generation of Agap2^-/-^ mice

*Agap2*(tm1.1Nhk) mice were generated as outlined below. E14TG2a in mouse embryonic stem (ES) cells was targeted with a vector containing 6.8kb and 3.2kb of flanking genomic DNA. This replaced 945 bp of *Agap2* genomic DNA (X126520053 to X12650998) containing part of exon 3 and exons 4 and 5. The replacement of this region with an internal ribosome entry site (IRES)-lacZ-neo selection cassette, generated a frameshift between exons 3 and 6.

This genomic region is present in all three AGAP2 isoforms; therefore, deleting it creates a null allele. Correctly targeted ES cells were identified using long-range PCR using the Expand Long Template PCR system (Roche). Primers X (5’-GAGCTATTCCAGAAGTAGTGAG-3’) and Y (5’-GTTTCCCAGTGTGTGACTGTCTC-3’) were used to sequence the IRES-lacZ-neo cassette and outside of the 3.2kb flanking region, respectively. Correctly targeted ES cells were injected into C57BL/6 blastocysts to generate chimeric mice that were bred to 129S5 mice and produced heterozygous mutant mice. Mice were maintained as heterozygotes by crossing *Agap2*^-/-^ mice wild-type C57Bl/6J mice, with 3 backcrosses every 5 generations.

For primary neuronal culture experiments, AGAP2 heterozygous females (*Agap2*^+/-^) and heterozygous males (*Agap2*^+/-^) were time mated with mouse embryos were collected between E16.5 – E18.5. Tail clips of mouse embryos were collected and genotyped. *Agap2*^-/-^ and littermate *Agap2*^+/+^ embryos were used for primary neuronal cultures. Adult *Agap2*^-/-^ and littermate *Agap2*^+/+^ mice of both sexes were used for biochemistry experiments.

### Genotyping

Genotyping was performed in-house by extracting genomic DNA from either the ear notches or tail clippings of juvenile or embryonic mice, respectively. Briefly, tissue samples were boiled at 95 °C for 60 minutes in alkaline lysis buffer (25 mM NaOH, 0.2 mM disodium EDTA in ddH_2_O, pH 12.0). After cooling at 4 °C, neutralization buffer (40 mM Tris-HCl in ddH_2_O, pH 5.0) was added to tissue samples. Extracted genomic DNA was amplified by PCR using a common reverse primer and two forward primers. Forward primers were (all 5’ to 3’), wild-type GTTCACATTGCCATTTCTGAC or mutant GAGCTATTCCAGAAGTAGTGAG, whereas common reverse was GGAGAACAATGAGAGGTGAAC.

### Generation of mCerulean-tagged AGAP2 isoforms

Plasmids encoding mCer-tagged versions of human AGAP2-A (NM_014770.4) and AGAP2-L (NM_001122772.3) were generated by from VectorBuilder. Both AGAP2 isoforms were tagged with mCer at their N-termini in an pRP[Exp] vector with expression driven via a CMV promotor. Mutations in mCer-AGAP2-L were generated using site-directed mutagenesis using custom primers (Eurogentec, Belgium). For each mutant, the following primers were used (base mismatch underlined): P187L Forward CCTCCTCCGCCGGCTC<u>T</u>CAAGCCTTGCAAGACC, reverse GGTCTTGCAAGGCTTG<u>A</u>GAGCCGGCGGAGGAGG; P301A Forward CCACCAACTCCGAGT<u>G</u>CAGCCACTGCTGTCACC, reverse GGTGACAGCAGTGGCTG<u>C</u>ACTCGGAGTTGGTGG; P405L Forward TTGAGCCGCTCCATTC<u>T</u>TGAACTGCGCCTGGGT, reverse ACCCAGGCGCAGTTCA<u>A</u>GAATGGAGCGGCTCAA; K419A/S420N Forward GATGCCAGGAGTGGGG<u>C</u>G<u>A</u>A<u>C</u>TCGCTCATCCACCGA, reverse TCGGTGGATGAGCGA<u>G</u>T<u>T</u>C<u>G</u>CCCCACTCCTGGCATC. Mutations were confirmed via Sanger Sequencing, Source Bioscience (Cambridge, UK).

### Nissl staining

For a detailed protocol please refer to (Coba *et al*, 2012). Free floating Sagital sections (30 μm) were taken from Interaural 1-2, whereas Coronal sections were obtained from the region Interaural 2.74-0.52 (1.74 main view) from both *Agap2*^+/+^ and *Agap2*^-/-^ mice. These serial sections were mounted into positively charged slides and left to dry overnight. The following day the slides were washed with PBS and placed in Nissl Stain (120 mM, 80 mM sodium acetate, 1 g Nissl (Cresyl Violet) for between 5 – 15 mins. The tissue on the slides was dehydrated by washes of 30%, 50%, 70% and 90% ethanol for 1 min, and then dehydrated in 100% ethanol for 5 mins. After dehydration, slices were washed in Xylene (company needed) for 5 mins twice and then immediately mounted in DPX mountant (VWR 360292F) solution. Slides were then left to dry at room temperature for between 24 – 48 hours.

### Hippocampal Neuronal Culture

*Agap2*^-/-^ and *Agap2*^+/+^ embryos were dissected from the pregnant mother and immediately decapitated, with heads were placed in Hibernate–E solution, while genotyping was performed. The hippocampi of embryos of the appropriate genotype were dissected, with the same genotype subsequently pooled. Hippocampi were digested in a 10 U/mL papain solution at 37°C for 20 min. The papain solution was neutralised using DMEM F12 supplemented with 10 % Foetal bovine serum and 1 % penicillin/streptomycin. The suspension was centrifuged for 5 minutes at 347 g at room temperature. Neurons were resuspended in supplemented Neurobasal media (2 % B27 supplement, 0.5 mM glutamine, and 1 % v/v Penicillin-Streptomycin). Each sample was added to 10 µl of Trypan blue stain to asses cell health. Isolated neurons were plated at 60,000 – 70,000 per coverslip for optical imaging and 100,000 for biochemistry on poly-D-lysine coated 25 mm glass coverslips (VWR International Ltd, Lutterworth, UK). Neurons were placed in a CO_2_ incubator at 37 °C for 45 minutes before the addition of supplemented Neurobasal media. After 2-3 days *in vitro* (DIV), 1 µM of cytosine arabinofuranoside was added to each well to inhibit glial proliferation. Hippocampal neurons were transfected with synaptophysin-pHluorin (sypHy) or mCer-AGAP2 plasmids between 7-10 DIV using Lipofectamine 2000 (ThermoFisher Scientific, 11668027) as per manufacturer’s instructions and imaged at DIV 13-15.

### Immunofluorescence

Neurons between 14 - 15 DIV were removed from culture medium and fixed in 4 % PFA in PBS solution for 20 min. Cells were washed with 50 mM NH_4_Cl in PBS for 10 min and then permeabilised in PBS supplemented with 0.1 % Triton X-100 and 1% bovine serum albumin. Cells were blocked with 1 % BSA in PBS overnight at 4°C, then incubated with primary antibody (AGAP2 1:200, vGLUT 1:1000, SV2A 1:2000, GFP 1:500) in 1% BSA/PBS for 2h at room temperature. Cells were washed with PBS three times, then incubated with secondary antibody (all 1:10,000) for the 1 hour at room temperature, before washing and mounting on Superfrost Plus™ Adhesion Microscope slides using FluorSave. Neurons were imaged using an Axio Observer Z1 inverted epifluorescence microscope (Zeiss, Germany) with an EC Plan-Neofluar 40x oil immersion objective (NA 1.3) and Colibri 7 LED light source (Zeiss). Images of neurons were acquired in the cyan (exciter 430 nm, beam splitter 455 nm, emitter 460-500 nm), green (exciter 475 nm, beam splitter 495 nm, emitter 500-550 nm), red (exciter 555 nm, beam splitter 570 nm, emitter 570-640 nm) range. Images were acquired using a Zeiss AxioCam 506 camera and the Zeiss ZEN Pro software. Images were analysed using the JaCoP-Plugin for Fiji is just ImageJ (FIJI), which displays Pearson’s coefficient as a linear relationship of vGLUT1 pixel intensity to AGAP2 pixel intensity. If not indicated otherwise, n numbers refer to the number of individual coverslips examined.

### Monitoring of SV recycling using sypHy

Neurons were removed from culture medium and mounted in a closed imaging chamber (Warner Instruments, RC-21BRFS). Neurons were perfused with imaging buffer (119 mM NaCl, 2.5 mM KCl, 2 mM CaCl_2_, 2 mM MgCl_2,_ 25 mM HEPES, 30 mM glucose at pH 7.4) supplemented with 50 μM DL-2-Amino-5-phosphonopentamoic acid and 10 μM 6-cyano-7-nitroquinoxaloine-2,3-dione. Neurons were stimulated using a Digitimer LTD MultiStim system-D330 stimulator (current output: 100 mA, current width: 1 ms) at for either 300 action potentials (10 Hz) or 400 action potentials (40 Hz). To reveal total sypHy fluorescence, cultures were challenged with alkaline imaging buffer (50 mM NH_4_Cl substituted for 50 mM NaCl) at the end of the experiment. All recordings were acquired using a Zeiss Axio Observer Z1 inverted epifluorescence microscope with a 40x 1.3 NA oil immersion objective. Images were acquired at a rate of 4 seconds in the green channel (exciter 450-490 nm, beam splitter 495 nm, emitter 500-550 nm) using a Zeiss AxioCam 506 camera and the Zeiss ZEN Pro software.

In specific instances, SV acidification was inhibited using Bafilomycin A1 to isolate SV fusion events. Neurons were stimulated with action potential trains that specifically mobilised either the ready-releasable pool (40 action potentials, 20 Hz) or reserve pool (1600 action potentials, 20 Hz). In experiments to determine the rate of SV acidification, sypHy fluorescence was quenched using a modified incubation buffer (119mM NaCl, 2mM MgCl_2_, 2.5mM KCl, 2 mM CaCl_2_, 30 mM D-glucose, 25 mM MES, pH 5.5). In this instance images were acquired every 2 seconds. A simple linear regression was applied to the fluorescence decay during the second application of acidic buffer, which reflects the acidification of SVs in the absence of surface sypHy signal.

In all cases, time-lapse images were analysed using FIJI and aligned using the Translation of the MBGReg plugin (Thévenaz *et al*, 1998). Regions of interest (ROIs) were 0.5 µm in diameter and placed on synaptic boutons that responded to stimulation within the field of view. Time Series Analyzer plugin (https://imagej.nih.gov/ij/plugins/time-series.html) was used to measure the fluorescence intensity across the entire trace. Following this, ROI Trace Selection v0.11 software, designed by D. Stewart (University of Edinburgh), was implemented to remove any outlier traces. The criteria for removal were no observed response from either the stimulation or perfusion of NH_4_Cl, or if the stimulation peak was higher than the NH_4_Cl peak. Data was normalised to baseline fluorescence (ΔF/F_0_). The ΔF/F_0_ was further normalised to either the stimulation peak or NH_4_Cl peak to evaluate endocytosis kinetics and exocytosis extent, respectively.

### TMR-dextran uptake assay

Neurons (DIV 13-14) were mounted in incubation buffer on the stage of a Zeiss Axio Observer Z1 inverted epifluorescence microscope with a 40x 1.3 NA oil immersion objective. Neurons were stimulated with a train of 400 action potentials (40 Hz) in the presence of 50 µM TMR-dextran in imaging buffer. Immediately after stimulation, neurons were perfused with imaging buffer to remove external TMR-dextran. After washing was complete, TMR-dextran fluorescence was captured in the red channel (exciter 538-562 nm, beam splitter 570 nm, emitter 570-640 nm). An image Z-stack was acquired between 5-9 fields of view for each coverslip, with coverslip number being the experimental n. Images were analysed in FIJI using the maximum entropy auto threshold plugin (https://imagej.net/ij/plugins/entropy.html) and the analyse particles (https://imagej.nih.gov/ij/developer/api/ij/ij/plugin/filter/ParticleAnalyzer.html) plugin (size = 0.23-0.91 µm^2^, circularity = 0.00-1.00) on Z-stack images that were collapsed using the Z–project image processing tool (https://imagej.net/imaging/z-functions). The number of labelled puncta from an unstimulated coverslip that was subjected to an identical protocol was subtracted from the stimulated coverslips to reveal the activity-dependent uptake of TMR-dextran.

Experiments examining TMR-dextran uptake in mCer-AGAP2 transfected neurons were performed in an identical manner until the start of image acquisition. In this case, an image of the transfected neurons was captured at 430 nm and 460-500 nm excitation and emission wavelengths. Immediately afterwards, the TMR-dextran uptake was captured as described above, with a Z-stack of images from 3-5 fields of view acquired. Images were then overlaid in FIJI and the length (in µm) of the transfected neurite was calculated using the Simple Neurite Tracer macro in FIJI (https://imagej.net/imagej-wiki-static/Neuroanatomy)(Arshadi *et al*, 2021). On the overlaid image the Time Series Analyzer plugin was applied to count the number of puncta on the transfected neurite.

### HRP uptake assay

Neurons (DIV 14-16) were transferred from culture medium to a chamber containing imaging buffer supplemented with 10 mg/ml HRP. Neurons were then stimulated with 400 action potentials (40 Hz), immediately washed and placed in fixative (2 % EM-Grade Glutaraldehyde, 2 % EM-Grade Paraformaldehyde, 20 mM sodium cacodylate, pH 7.4) for 30 minutes at 37 °C. After fixation, neurons were washed with 0.1 M sodium cacodylate buffer, then incubated in SIGMAFAST 3,3’-diaminobenzidine for 4 minutes at room temperature. After development of colour, cells were washed with 0.1 M sodium cacodylate buffer before incubation with 1 % osmium tetroxide in sodium cacodylate buffer for 30 minutes at room temperature. After further washing with 0.1 M sodium cacodylate buffer, neurons were stored in sterile H_2_O at 4 °C. Ethanol sequential dehydration was then performed at the concentrations: 50%, 70%, 90%, and 100% at 10-minute intervals. Subsequently, coverslips were submerged in pure propylene oxide for 20 minutes. After this time period, propylene oxide was removed and a 1:1 mixture of propylene oxide and resin was placed on coverslips and incubated overnight with rocking at room temperature. After evaporation of propylene oxide, additional pure resin was added for 4 hours at room temperature. Neurons were embedded in Durcupan epoxy resin overnight at 37 °C; thereafter, resin blocks were submerged in liquid nitrogen to remove the coverslips.

Resin blocks were sectioned at 50 nm using a Microtome (LEICA) with a diamond knife (Agar Scientific, AGG339-7). Sections were placed on grids (Agar Scientific, AGG2200C) and post-stained with 2 % uranyl acetate for 20 minutes and lead citrate for 10 minutes respectively. Grids were imaged using a JEOL TEM-1400 Plus transmission electron microscope. Between 10-30 fields of view per coverslip were acquired at 8000x magnification. The presence of HRP-labelled SVs or endosomes were considered to define nerve terminals, and structures with a diameter over 100 nm were designated as bulk endosomes. Endosome size was evaluated using the measure tool in FIJI (https://imagej.net/ij/docs/tools.html) and calculated as the mean of the longest axis of the endosome and its perpendicular width.

### Synaptosome preparation

Forebrain synaptosomes were prepared from adult (> 2 months) mice of either sex. Adult mice were culled via rising concentrations of CO_2,_ and confirmation of death was achieved via decapitation. The brain was quickly dissected, and the cerebellum was removed. Forebrains were homogenised in Tris-buffered sucrose (0.32 M sucrose, 1 mM EDTA, 5 mM Tris, pH 7.4) and centrifuged at 1,075 g for 10 minutes at 4 °C (Avanti JXN – 26, Beckman Coulter, 25.50 rotor). Next, the supernatant (S1) was centrifuged at 20,200 *g* at 4 °C for 15 min. The supernatant (S2) was discarded, and the pellet (P2) was resuspended in Hepes Buffered Krebs (118.5 mM NaCl, 4.7 mM KCl, 1.18 mM MgSO_4_, 10 mM Glucose, 1 mM Na_2_HPO_4_, 20 mM HEPES). After a 2 min centrifugation in a chilled microfuge (Hettich, MIKRO 22R), the synaptosome pellet was resuspended in lysis buffer (1% Triton X-100, 25 mM Tris-HCl, pH 7.4, 150 mM NaCl, 1 mM EGTA, 1 mM EDTA, 1 mM PMSF, pH 7.4) supplemented with cOmplete EDTA-free protease inhibitor for 15 min on ice. After the incubation, the synaptosomal lysate was centrifuged at maximum speed in a chilled microfuge for 5 min. The supernatant was aliquoted and used for Western blotting analysis.

For subcellular fractionation, rat brains were prepared in an identical manner to mouse P2 synaptosomes. After this point, the P2 pellet was resuspended in chilled 0.32 M sucrose buffer and incubated with 1 M HEPES / NaOH solution (pH 7.4) for 30 min. The suspended P2 fraction was centrifuged at 32,900 g for 20 min at 4°C, then the samples were collected from the supernatant (LS1) and pellet (LP1). The LS1 was then spun at 135,000 g for 2 h at 4°C to obtain the pellet (LP2). The LP2 fraction was resuspended in 40 mM sucrose solution. The protein concentrations of crude synaptosome fractions were adjusted 1mg/ml.

### Western blotting

Synaptosomes or fractionated brain samples were separated using SDS-PAGE and transferred to nitrocellulose membrane using a Bio-Rad Mini Trans-Blot Cell transfer apparatus. The membrane was then incubated for 1 h in Intercept blocking buffer before overnight incubation rotating at 4℃ in blocking buffer containing 0.1% Tween-20 and the respective primary antibody (AGAP2 1:900; Akt 1:1000; β-actin 1:10000; CAMKV 1:1000; CDKL5 1:500; Clathrin heavy chain 1:1000; dynamin-1 1:1000; endophilin 1:500; GSK3 1:100; synaptophysin 1:1000; VAMP2 1:1000; VAMP4 1:1000). Membranes were washed three times for 10 min in washing buffer (PBS plus 0.1% Tween-20) before a 2 h incubation with secondary antibody (all 1:10000) under rotation. Fluorescence intensity was detected using the Licor-Odyssey fluorescent imaging system and Licor Image Studio Lite software (version 5.2).

### Proteomics-sample preparation, data acquisition, and analysis

Synaptosomes were suspended in 5 % SDS in 50 mM triethylammonium bicarbonate (TEAB) pH 8.5. Protein concentration was determined using a bicinchoninic acid protein assay (Thermo Scientific). A total of 50 µg protein was reduced by incubation with 5 mM tris(2-carboxyethyl)phosphine for 15 min at 65°C, and alkylated with 10 mM iodoacetamide for 30 min at room temperature in the dark. Protein digestion was performed using commercially available suspension traps following the manufacturer’s guidelines (ProtiFi™, Huntington NY), with some modifications: Five washes with methanol:TEAB pH 7.2 (90:10) were performed, and digestion was performed with 25 µl of 50 mM TEAB, pH 8.0 containing trypsin (1:10 ratio of trypsin to protein) overnight at 37°C. Peptide eluates were dried under vacuum centrifugation before storage at -80°C.

Liquid chromatography (LC) was performed using an Evosep One system with a 15 cm Aurora Elite C18 column with integrated captive spray emitter (IonOpticks) at 50 °C. Buffer A was 0.1 % formic acid in HPLC water, buffer B was 0.1 % formic acid in acetonitrile. Immediately prior to LC-MS, peptides were resuspended in 30 µl of buffer A and a volume equivalent to 500 ng was loaded onto the LC system-specific C18 EvoTips, according to manufacturer instructions, and subjected to the predefined Whisper-Zoom 20 SPD protocol (where the gradient is 0-35 % buffer B, 200 nl/min, for 58 minutes, 20 samples per day were permitted). The Evosep One was used in line with a timsToF-HT mass spectrometer (MS, Bruker) operated in diaPASEF mode. Mass and IM ranges were 300-1200 *m/z* and 0.6-1.45 1/*K_0_*, diaPASEF was performed as previously(Frey *et al*, 2025) using variable width IM-*m/z* windows without overlap. TIMS ramp and accumulation times were 100 ms, total cycle time was ∼1.8 seconds. Collision energy was applied in a linear fashion, where ion mobility = 0.6-1.6 1/K_0_, and collision energy = 20 - 59 eV.

Spectra were analysed using DIA-NN 1.9 (Demichev *et al*, 2020), and searched against a SwissProt Mus musculus fasta file (containing 17511 database entries with isoforms, downloaded on 2023/02/27) and contaminant database (Frankenfield *et al*, 2022). The enzyme specificity was set to trypsin, one missed cleavage allowed, cysteine carbamidomethylation defined as a fixed modification. A protein and peptide false discovery rate (FDR) of less than 1% was employed, and MS1 and MS2 mass accuracy set to 15 ppm. The resulting protein group quantification (report.pg_matrix.tsv) was subjected to analysis in the R programming language in Rstudio. The matrix was filtered to automatically exclude contaminants and include proteins identified by ≥2 peptides, and presence in at least 2/6 replicates per condition. Protein group intensities were log2 transformed and subjected to statistical analysis using limma (Ritchie *et al*, 2015), including T-tests with FDR correction for multiple comparisons.

### Quantification and statistical analysis

All data and statistical analysis were performed using Microsoft Excel and Prism Software version 11.0.1 (GraphPad Inc.). No statistical methods were used to predetermine sample sizes. Both randomization and blinding were applied to coverslips prior to fluorescence imaging and analysis. Statistical tests were applied based on the distribution of the datasets measured using D’Agostino-Pearson normality test. All data is presented as mean ± SEM, with significance set at ns P > 0.05, ^∗^P < 0.05, ^∗∗^P < 0.01, ^∗∗∗^P< 0.001. For all data, n represents the number of coverslips, and N represents the number of independent cell culture preparations. The sypHy traces display average values for individual time points. Mann-Whitney (two-tailed) tests were used to compare non-Gaussian data sets. Student’s t test (two-tailed) and analyses of variance (ANOVA) followed by Dunnett’s *post-hoc* test were used to compare normally distributed data sets. All statistical information is provided in Supplementary Table 2.

## Data Availability

The untargeted proteomics data, an empirical spectral library used to search the samples, and a sample and data relationship format (SDRF) file have been deposited to the ProteomeXchange Consortium (1) via the PRIDE partner repository (2) with the dataset identifier PXD087295 (Reviewer access details: Reviewers can access the dataset by logging in to the PRIDE website using the Project accession: PXD087295 and Token: xRYhDentypsZ).

---

**Supplementary Figure 1:**
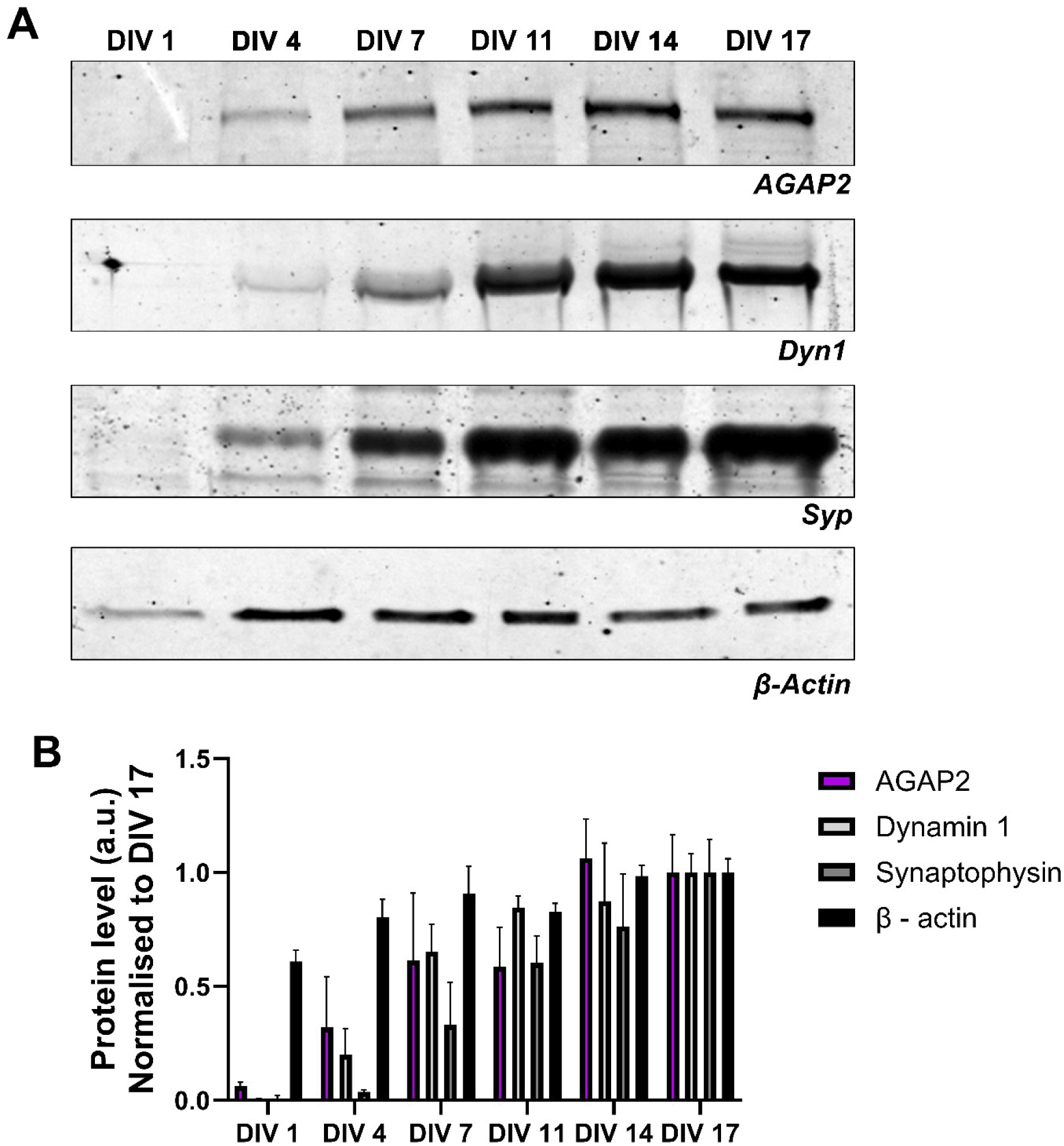
AGAP2 displays a similar pattern of developmental expression to other presynaptic proteins. Primary hippocampal cultures of wild-type neurons were lysed on day *in vitro* (DIV) 1, 3, 5, 7, 11 and 17 and then subjected to Western blotting for AGAP2, dynamin-1, synaptophysin and β-actin. (A) Representative blots. (B) Quantification of protein levels after normalisation of both β-actin and DIV 17 ± SEM.

**Supplementary Figure 2:**
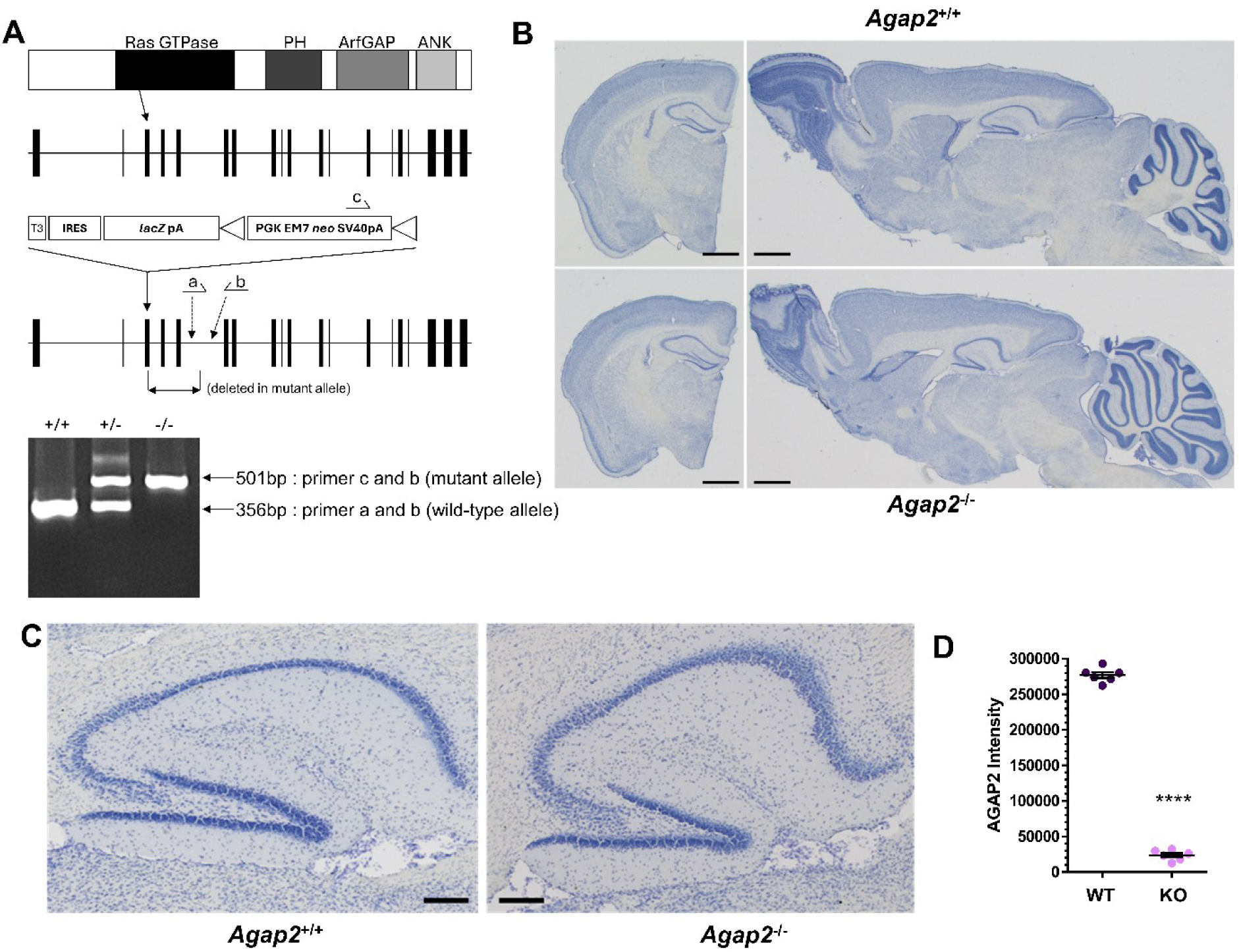
Agap2^-/-^ mice display no gross defects in brain morphology. (**A**) Generation of *Agap2*^-/-^ mice. A lacZ-neo selection cassette replaced 945 bp of *Agap2* genomic DNA containing part of exon 3 and exons 4 and 5. This generated a frameshift between exons 3 and 6. Confirmation the creation of a null *Agap2* allele was confirmed via PCR with primers that confirmed expression of wild-type (primers a and b) or mutant (primers a and c) allele. (**B,C**) Brains from both *Agap2*^+/+^ and *Agap2*^-/-^ mice between 2-3 months old were sectioned and subjected to Nissl staining. Representative images of staining are displayed (**B:** scale bar = 1.44 mm; **C**: scale bar = 200 μm). (**D**) Synaptosomes (P2 fraction) from both WT and KO adult mice were subjected to label-free DIA mass spectrometry analysis. Bar graph displays the intensity of signal for both WT and KO ± SEM (Unpaired two-sided t test, p < 0.0001).

**Supplementary Figure 3:**
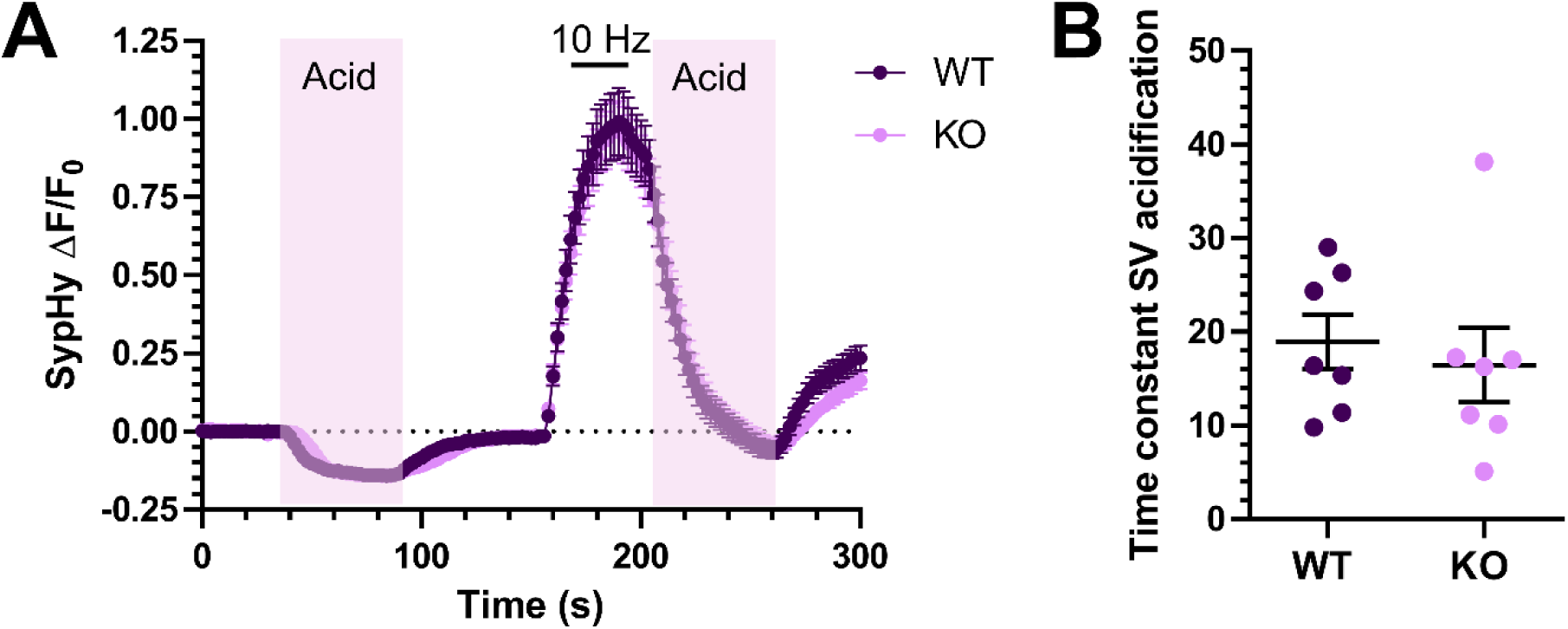
Agap2^-/-^ neurons display unaltered SV acidification. Primary hippocampal cultures of *Agap2*^+/+^ (WT) and *Agap2*^-/-^ (KO) neurons were transfected with sypHy at 7-10 DIV and used at 13-15 DIV. Neurons were challenged with two 30 s pulses of impermeant acidic buffer, either before or immediately after a train of 300 action potentials (10 Hz). (**A**) The sypHy time course is displayed ± SEM, with acid pulses highlighted as lilac vertical bars and stimulation by a horizontal bar. (**B**) The time constant (τ) of the decay in sypHy fluorescence after the second acid challenge is displayed ± SEM (Unpaired two-sided t test, p = 0.621).

**Supplementary Figure 4:**
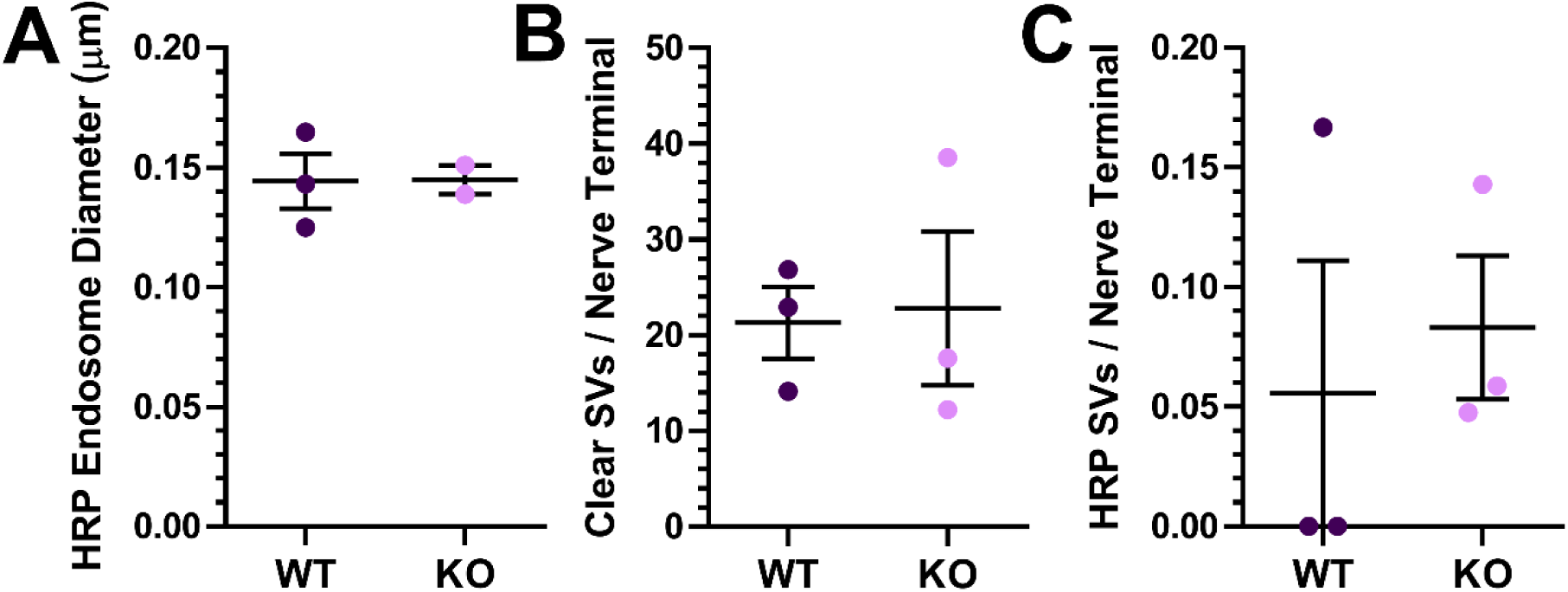
Additional HRP uptake data. Primary hippocampal cultures of *Agap2*^+/+^ (WT) and *Agap2*^-/-^ (KO) neurons were challenged with a train of 400 action potentials (40 Hz) in the presence of 10 mg/ml horse radish peroxidase (HRP). All cultures were fixed immediately after stimulation. (**A**) Quantification of the diameter of HRP-labelled endosomes ± SEM (WT n=3, KO n=2, unpaired two-tailed t test p = 0.971). (**B,C**) Quantification of the number of either clear (**B**) or HRP-labelled (**C**) SVs ± SEM (WT n=3, KO n=3, unpaired two-tailed t test, **B**: p = 0.874; **C**: p = 0.685).

**Supplementary Table 2.**
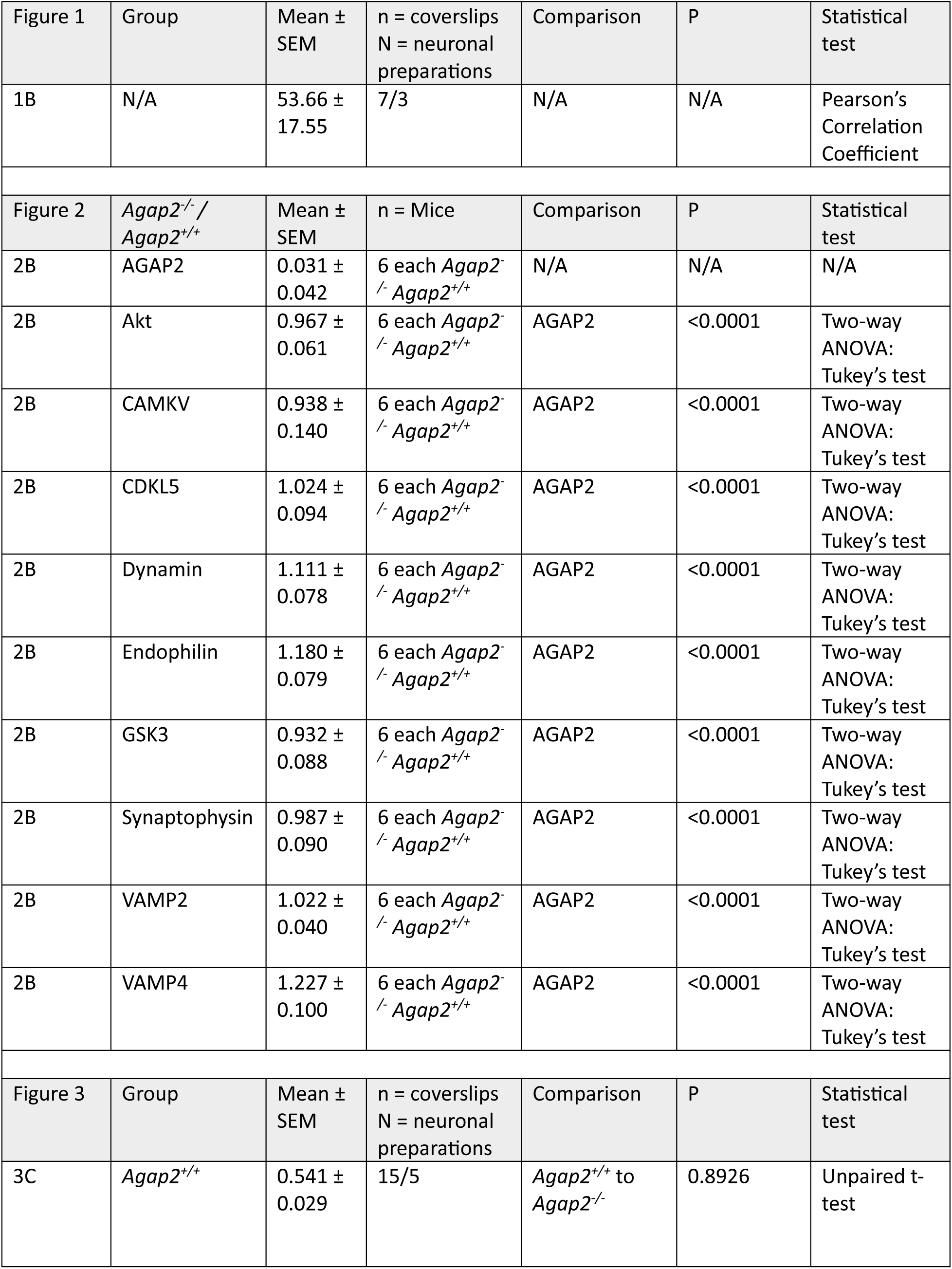
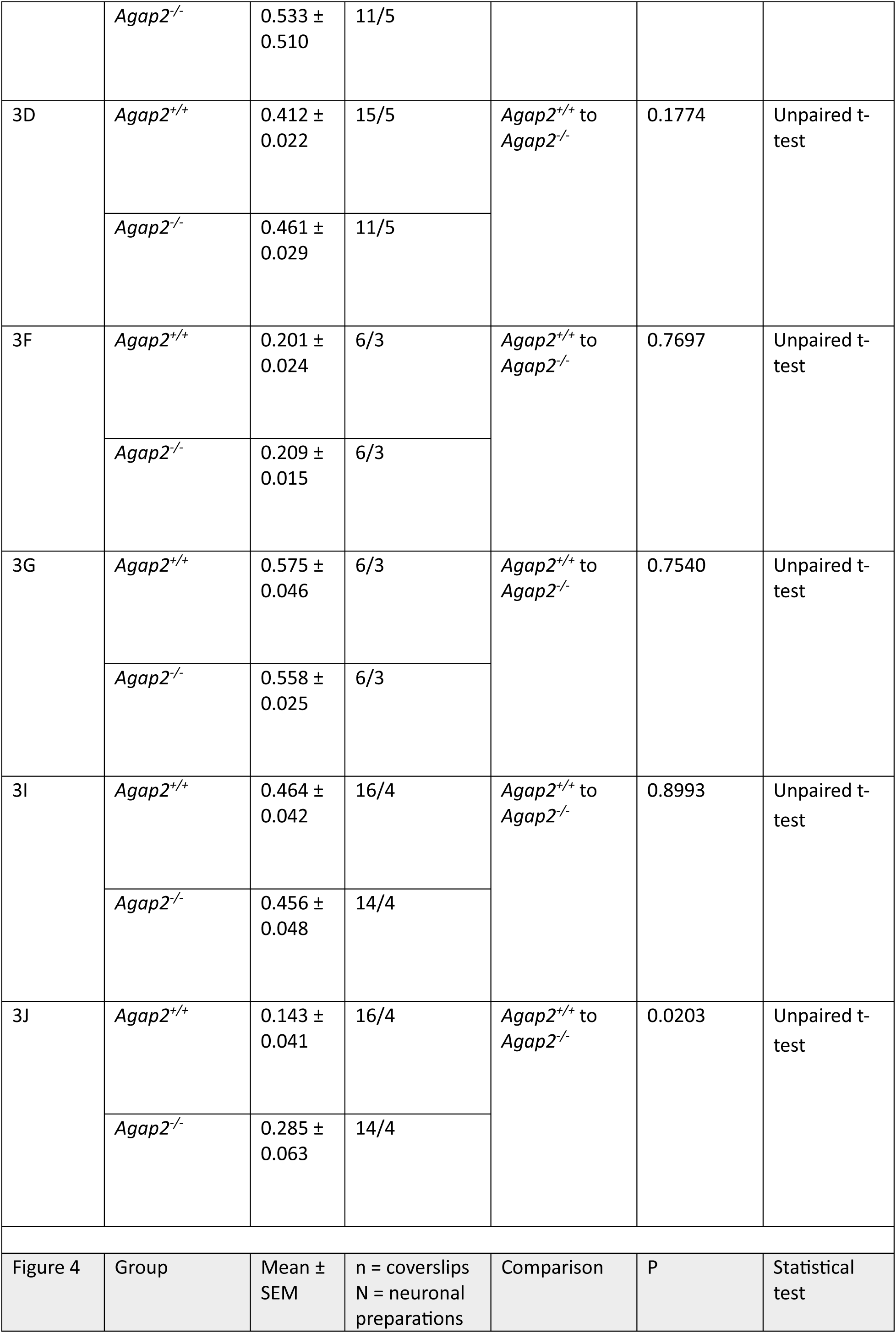
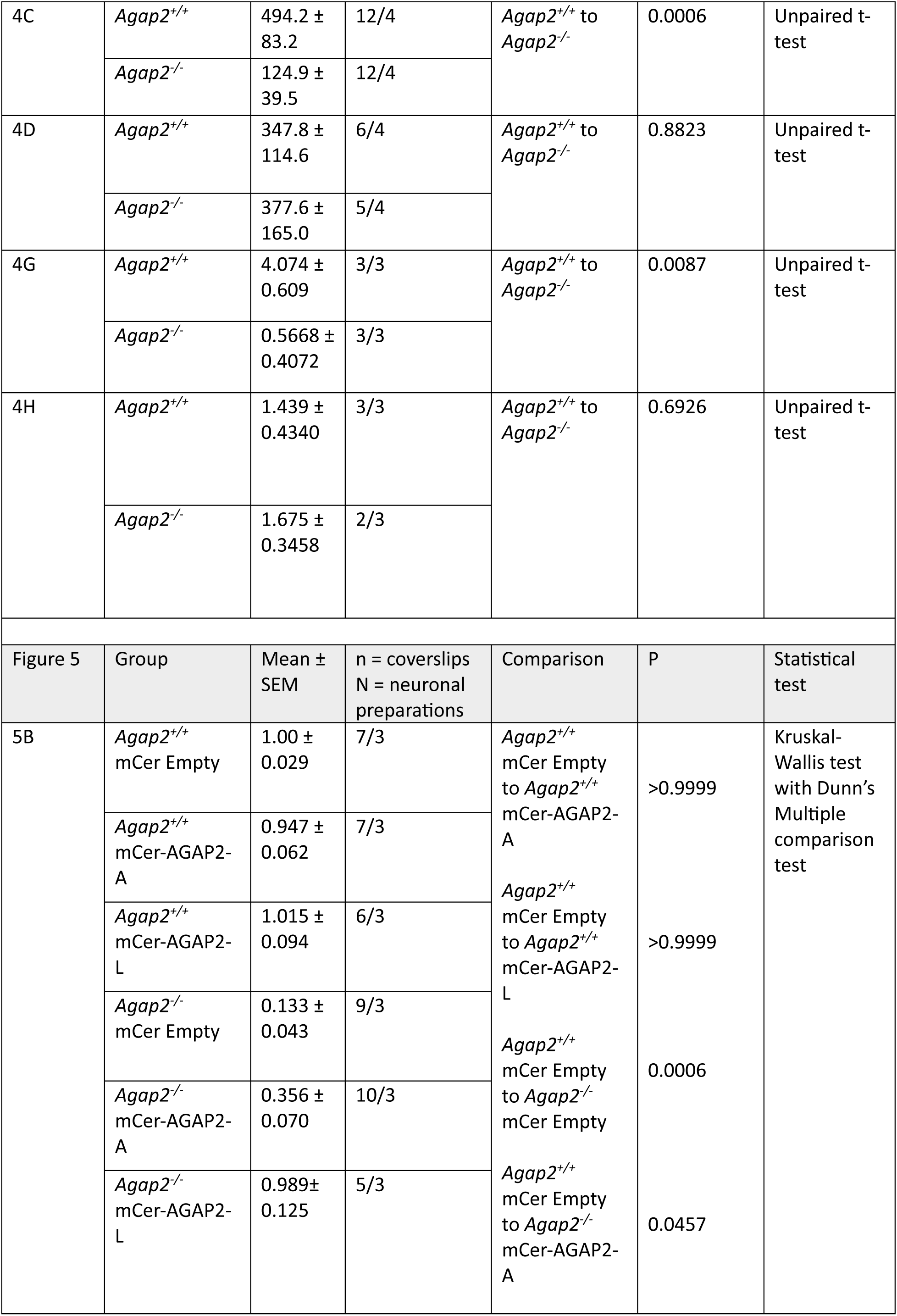
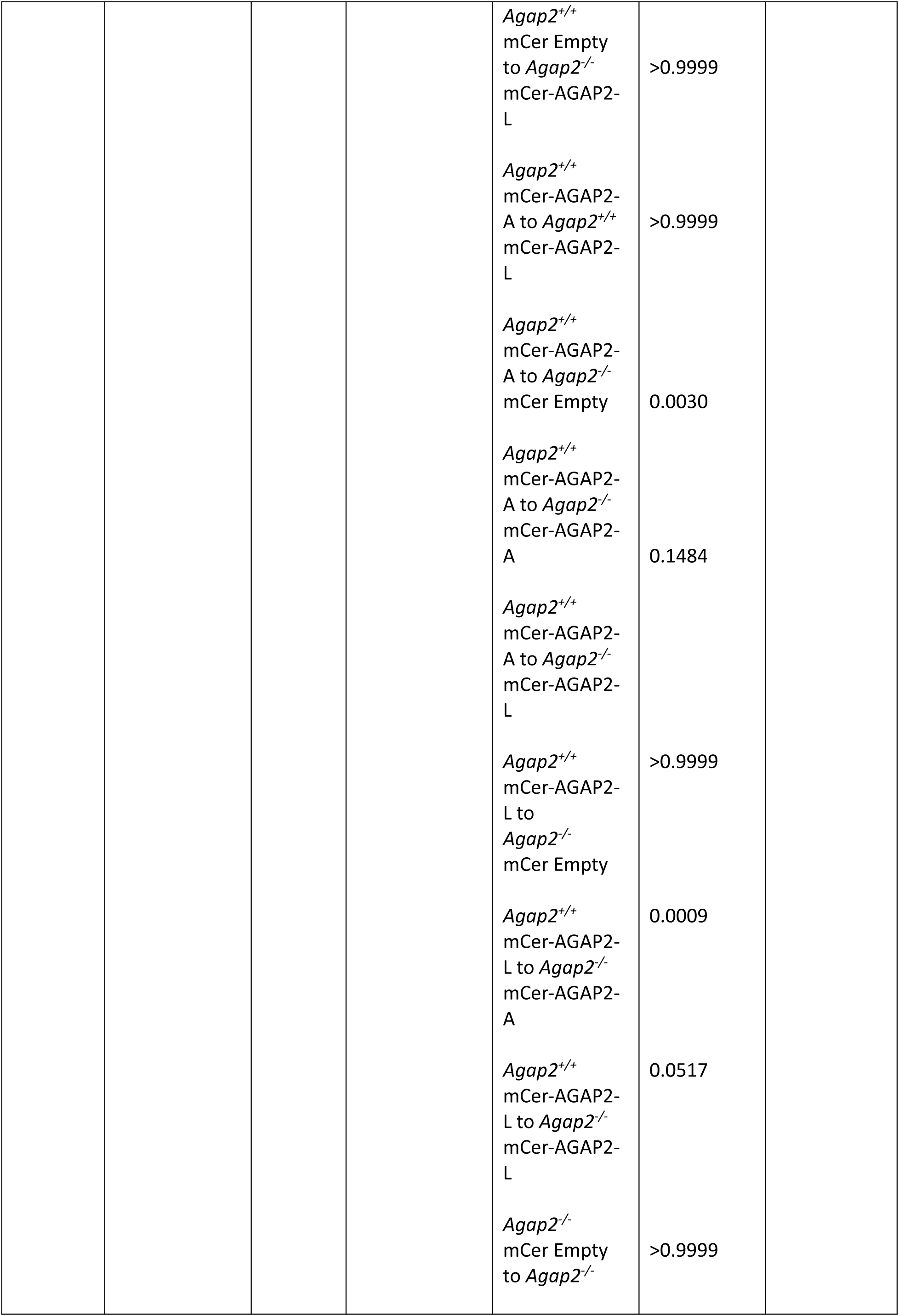
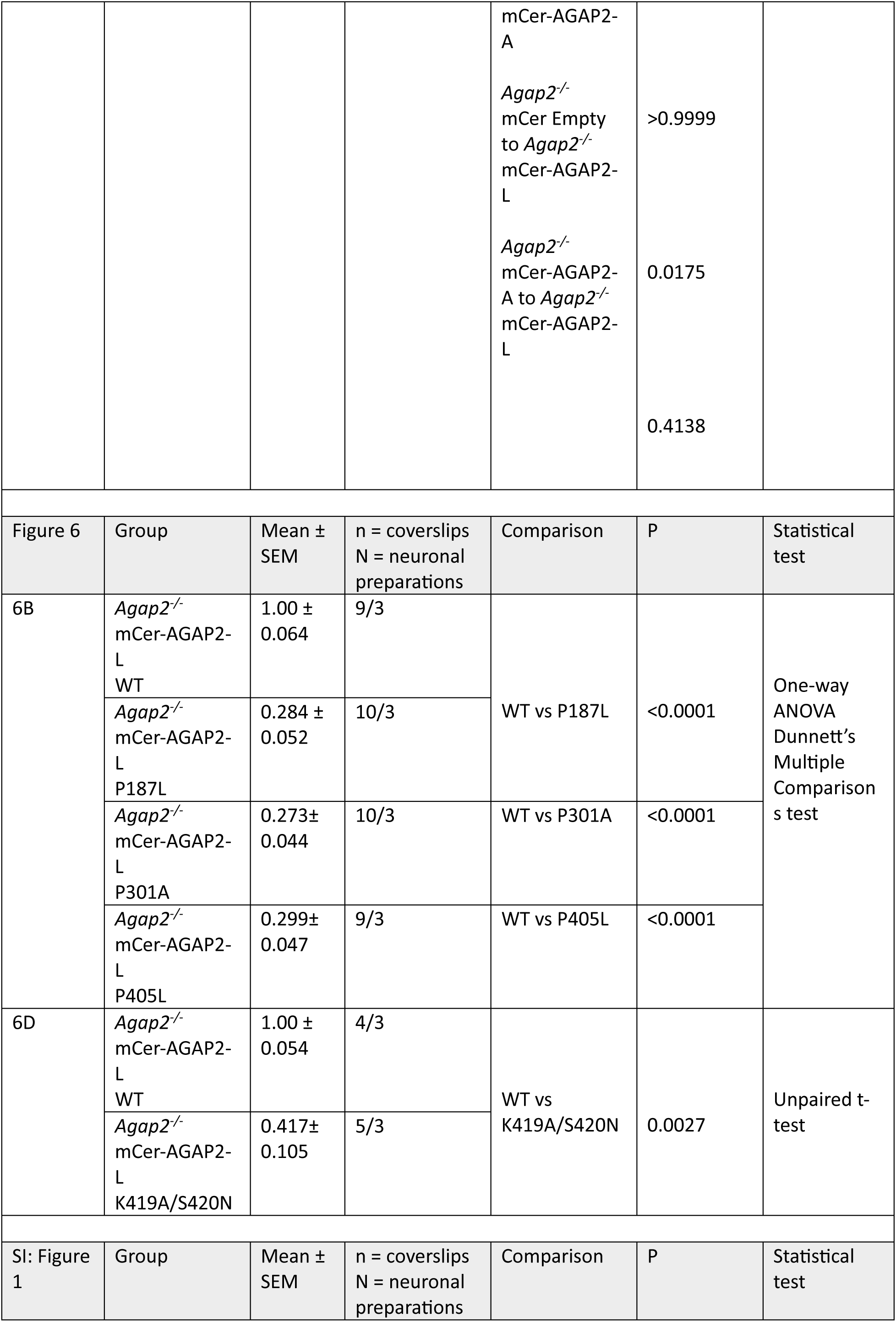
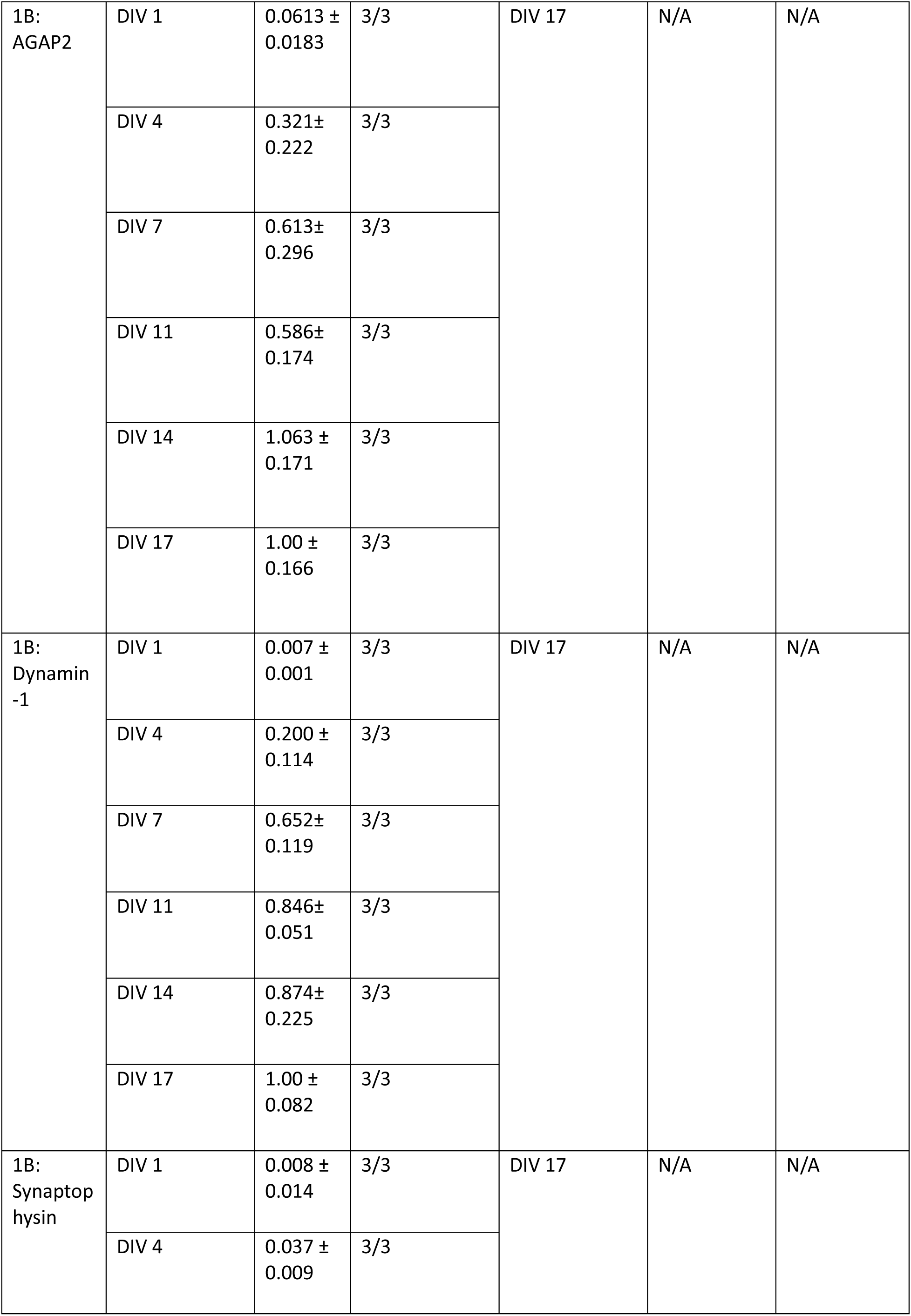
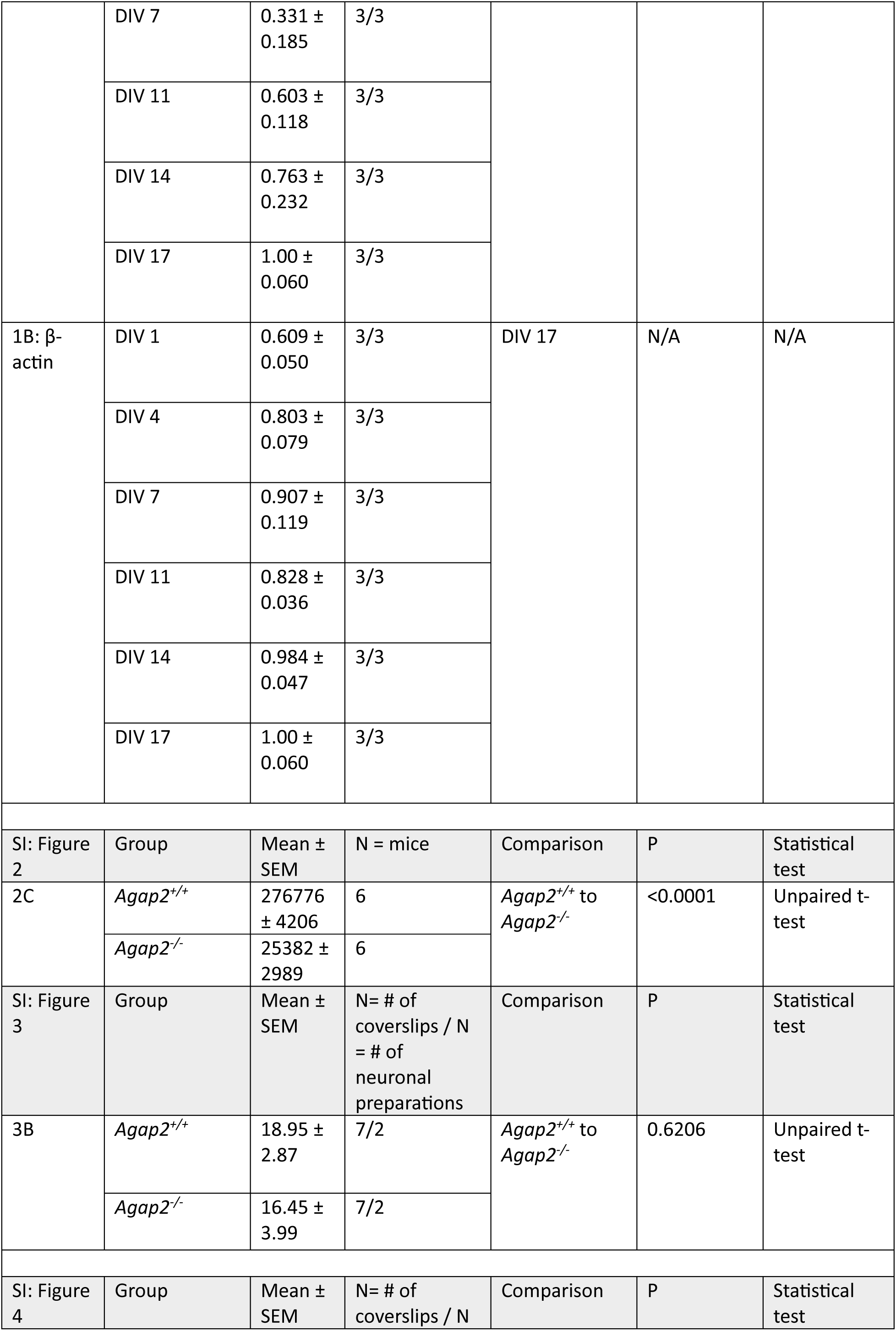
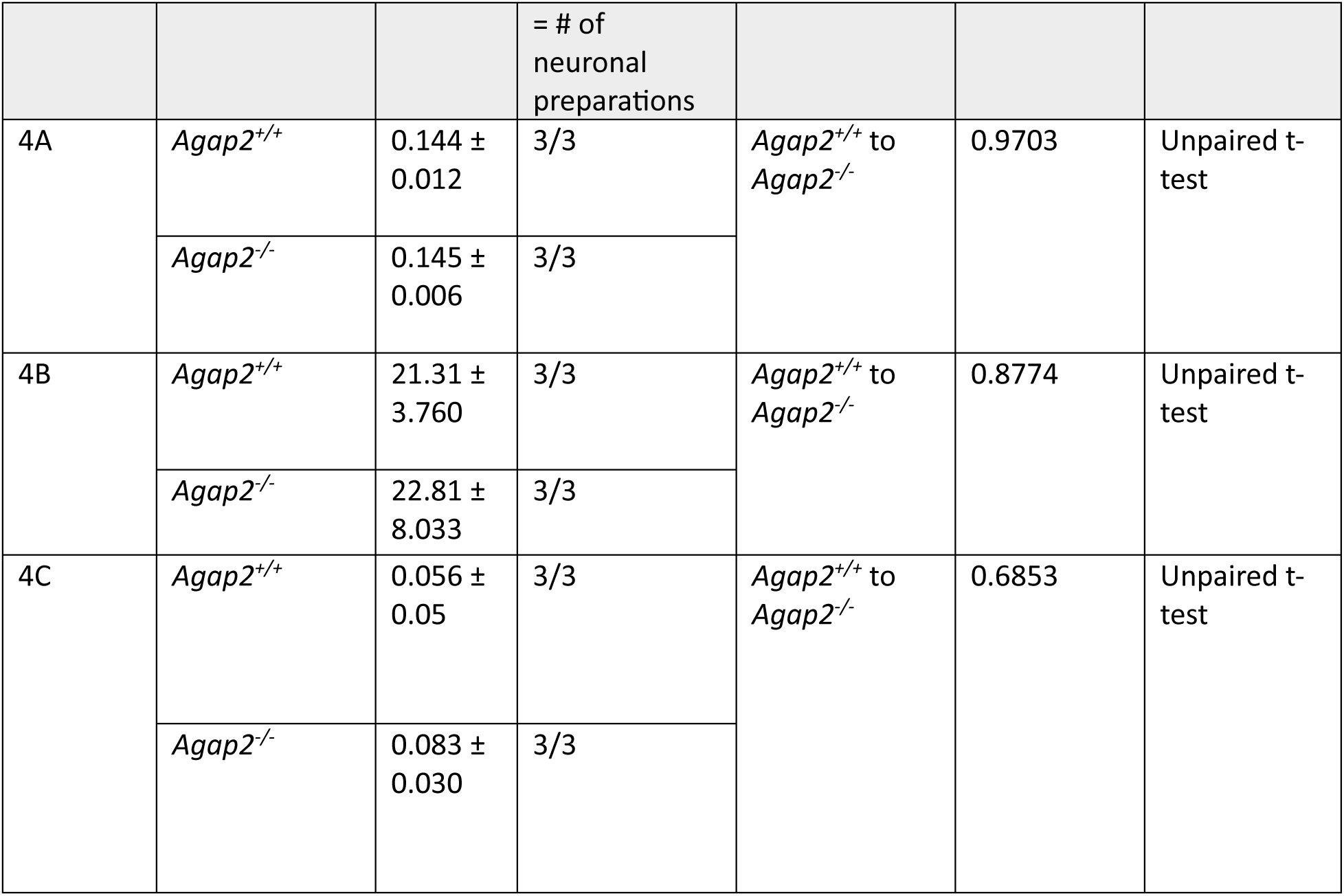
Table reporting statistical analysis.

| Figure 1 | Group | Mean ± SEM | n = coverslips<br>N = neuronal preparations | Comparison | P | Statistical test |
|---|---|---|---|---|---|---|
| 1B | N/A | 53.66 ± 17.55 | 7/3 | N/A | N/A | Pearson’s Correlation Coefficient |
| Figure 2 | *Agap2<sup>-/-</sup> / Agap2<sup>+/+</sup>* | Mean ± SEM | n = Mice | Comparison | P | Statistical test |
| 2B | AGAP2 | 0.031 ± 0.042 | 6 each *Agap2<sup>-/-</sup> Agap2<sup>+/+</sup>* | N/A | N/A | N/A |
| 2B | Akt | 0.967 ± 0.061 | 6 each *Agap2<sup>-/-</sup> Agap2<sup>+/+</sup>* | AGAP2 | <0.0001 | Two-way ANOVA: Tukey’s test |
| 2B | CAMKV | 0.938 ± 0.140 | 6 each *Agap2<sup>-/-</sup> Agap2<sup>+/+</sup>* | AGAP2 | <0.0001 | Two-way ANOVA: Tukey’s test |
| 2B | CDKL5 | 1.024 ± 0.094 | 6 each *Agap2<sup>-/-</sup> Agap2<sup>+/+</sup>* | AGAP2 | <0.0001 | Two-way ANOVA: Tukey’s test |
| 2B | Dynamin | 1.111 ± 0.078 | 6 each *Agap2<sup>-/-</sup> Agap2<sup>+/+</sup>* | AGAP2 | <0.0001 | Two-way ANOVA: Tukey’s test |
| 2B | Endophilin | 1.180 ± 0.079 | 6 each *Agap2<sup>-/-</sup> Agap2<sup>+/+</sup>* | AGAP2 | <0.0001 | Two-way ANOVA: Tukey’s test |
| 2B | GSK3 | 0.932 ± 0.088 | 6 each *Agap2<sup>-/-</sup> Agap2<sup>+/+</sup>* | AGAP2 | <0.0001 | Two-way ANOVA: Tukey’s test |
| 2B | Synaptophysin | 0.987 ± 0.090 | 6 each *Agap2<sup>-/-</sup> Agap2<sup>+/+</sup>* | AGAP2 | <0.0001 | Two-way ANOVA: Tukey’s test |
| 2B | VAMP2 | 1.022 ± 0.040 | 6 each *Agap2<sup>-/-</sup> Agap2<sup>+/+</sup>* | AGAP2 | <0.0001 | Two-way ANOVA: Tukey’s test |
| 2B | VAMP4 | 1.227 ± 0.100 | 6 each *Agap2<sup>-/-</sup> Agap2<sup>+/+</sup>* | AGAP2 | <0.0001 | Two-way ANOVA: Tukey’s test |
| Figure 3 | Group | Mean ± SEM | n = coverslips<br>N = neuronal preparations | Comparison | P | Statistical test |
| 3C | *Agap2<sup>+/+</sup>* | 0.541 ± 0.029 | 15/5 | *Agap2<sup>+/+</sup>* to *Agap2<sup>-/-</sup>* | 0.8926 | Unpaired t-test |
|  | *Agap2<sup>-/-</sup>* | 0.533 ± 0.510 | 11/5 |  |  |  |
| 3D | *Agap2<sup>+/+</sup>* | 0.412 ± 0.022 | 15/5 | *Agap2<sup>+/+</sup>* to *Agap2<sup>-/-</sup>* | 0.1774 | Unpaired t-test |
|  | *Agap2<sup>-/-</sup>* | 0.461 ± 0.029 | 11/5 |  |  |  |
| 3F | *Agap2<sup>+/+</sup>* | 0.201 ± 0.024 | 6/3 | *Agap2<sup>+/+</sup>* to *Agap2<sup>-/-</sup>* | 0.7697 | Unpaired t-test |
|  | *Agap2<sup>-/-</sup>* | 0.209 ± 0.015 | 6/3 |  |  |  |
| 3G | *Agap2<sup>+/+</sup>* | 0.575 ± 0.046 | 6/3 | *Agap2<sup>+/+</sup>* to *Agap2<sup>-/-</sup>* | 0.7540 | Unpaired t-test |
|  | *Agap2<sup>-/-</sup>* | 0.558 ± 0.025 | 6/3 |  |  |  |
| 3I | *Agap2<sup>+/+</sup>* | 0.464 ± 0.042 | 16/4 | *Agap2<sup>+/+</sup>* to *Agap2<sup>-/-</sup>* | 0.8993 | Unpaired t-test |
|  | *Agap2<sup>-/-</sup>* | 0.456 ± 0.048 | 14/4 |  |  |  |
| 3J | *Agap2<sup>+/+</sup>* | 0.143 ± 0.041 | 16/4 | *Agap2<sup>+/+</sup>* to *Agap2<sup>-/-</sup>* | 0.0203 | Unpaired t-test |
|  | *Agap2<sup>-/-</sup>* | 0.285 ± 0.063 | 14/4 |  |  |  |
| Figure 4 | Group | Mean ± SEM | n = coverslips<br>N = neuronal preparations | Comparison | P | Statistical test |
| 4C | *Agap2<sup>+/+</sup>* | 494.2 ± 83.2 | 12/4 | *Agap2<sup>+/+</sup>* to *Agap2<sup>-/-</sup>* | 0.0006 | Unpaired t-test |
|  | *Agap2<sup>-/-</sup>* | 124.9 ± 39.5 | 12/4 |  |  |  |
| 4D | *Agap2<sup>+/+</sup>* | 347.8 ± 114.6 | 6/4 | *Agap2<sup>+/+</sup>* to *Agap2<sup>-/-</sup>* | 0.8823 | Unpaired t-test |
|  | *Agap2<sup>-/-</sup>* | 377.6 ± 165.0 | 5/4 |  |  |  |
| 4G | *Agap2<sup>+/+</sup>* | 4.074 ± 0.609 | 3/3 | *Agap2<sup>+/+</sup>* to *Agap2<sup>-/-</sup>* | 0.0087 | Unpaired t-test |
|  | *Agap2<sup>-/-</sup>* | 0.5668 ± 0.4072 | 3/3 |  |  |  |
| 4H | *Agap2<sup>+/+</sup>* | 1.439 ± 0.4340 | 3/3 | *Agap2<sup>+/+</sup>* to *Agap2<sup>-/-</sup>* | 0.6926 | Unpaired t-test |
|  | *Agap2<sup>-/-</sup>* | 1.675 ± 0.3458 | 2/3 |  |  |  |
| Figure 5 | Group | Mean ± SEM | n = coverslips<br>N = neuronal preparations | Comparison | P | Statistical test |
| 5B | *Agap2<sup>+/+</sup>*<br>mCer Empty | 1.00 ± 0.029 | 7/3 | *Agap2<sup>+/+</sup>* mCer Empty to *Agap2<sup>+/+</sup>* mCer-AGAP2-A<br>*Agap2<sup>+/+</sup>* mCer Empty to *Agap2<sup>+/+</sup>* mCer-AGAP2-L<br>*Agap2<sup>+/+</sup>* mCer Empty to *Agap2<sup>-/-</sup>* mCer Empty<br>*Agap2<sup>+/+</sup>* mCer Empty to *Agap2<sup>-/-</sup>* mCer-AGAP2-A | >0.9999<br>>0.9999<br>0.0006<br>0.0457 | Kruskal-Wallis test with Dunn’s Multiple comparison test |
|  | *Agap2<sup>+/+</sup>*<br>mCer-AGAP2-A | 0.947 ± 0.062 | 7/3 |  |  |  |
|  | *Agap2<sup>+/+</sup>*<br>mCer-AGAP2-L | 1.015 ± 0.094 | 6/3 |  |  |  |
|  | *Agap2<sup>-/-</sup>*<br>mCer Empty | 0.133 ± 0.043 | 9/3 |  |  |  |
|  | *Agap2<sup>-/-</sup>*<br>mCer-AGAP2-A | 0.356 ± 0.070 | 10/3 |  |  |  |
|  | *Agap2<sup>-/-</sup>*<br>mCer-AGAP2-L | 0.989± 0.125 | 5/3 |  |  |  |
|  |  |  |  | *Agap2<sup>+/+</sup>* mCer Empty to *Agap2<sup>-/-</sup>* mCer-AGAP2-L<br>*Agap2<sup>+/+</sup>* mCer-AGAP2-A to *Agap2<sup>+/+</sup>* mCer-AGAP2-L<br>*Agap2<sup>+/+</sup>* mCer-AGAP2-A to *Agap2<sup>-/-</sup>* mCer Empty<br>*Agap2<sup>+/+</sup>* mCer-AGAP2-A to *Agap2<sup>-/-</sup>* mCer-AGAP2-A<br>*Agap2<sup>+/+</sup>* mCer-AGAP2-A to *Agap2<sup>-/-</sup>* mCer-AGAP2-L<br>*Agap2<sup>+/+</sup>* mCer-AGAP2-L to *Agap2<sup>-/-</sup>* mCer Empty<br>*Agap2<sup>+/+</sup>* mCer-AGAP2-L to *Agap2<sup>-/-</sup>* mCer-AGAP2-A<br>*Agap2<sup>+/+</sup>* mCer-AGAP2-L to *Agap2<sup>-/-</sup>* mCer-AGAP2-L<br>*Agap2<sup>-/-</sup>* mCer Empty to *Agap2<sup>-/-</sup>* | >0.9999<br>>0.9999<br>0.0030<br>0.1484<br>>0.9999<br>0.0009<br>0.0517<br>>0.9999 |  |
|  |  |  |  | mCer-AGAP2-A<br>*Agap2<sup>-/-</sup>* mCer Empty to *Agap2<sup>-/-</sup>* mCer-AGAP2-L<br>*Agap2<sup>-/-</sup>* mCer-AGAP2-A to *Agap2<sup>-/-</sup>* mCer-AGAP2-L | >0.9999<br>0.0175<br>0.4138 |  |
| Figure 6 | Group | Mean ± SEM | n = coverslips<br>N = neuronal preparations | Comparison | P | Statistical test |
| 6B | *Agap2<sup>-/-</sup>*<br>mCer-AGAP2-L<br>WT | 1.00 ± 0.064 | 9/3 | WT vs P187L | <0.0001 | One-way ANOVA Dunnett’s Multiple Comparisons test |
|  | *Agap2<sup>-/-</sup>*<br>mCer-AGAP2-L<br>P187L | 0.284 ± 0.052 | 10/3 |  |  |  |
|  | *Agap2<sup>-/-</sup>*<br>mCer-AGAP2-L<br>P301A | 0.273± 0.044 | 10/3 | WT vs P301A | <0.0001 |  |
|  | *Agap2<sup>-/-</sup>*<br>mCer-AGAP2-L<br>P405L | 0.299± 0.047 | 9/3 | WT vs P405L | <0.0001 |  |
| 6D | *Agap2<sup>-/-</sup>*<br>mCer-AGAP2-L<br>WT | 1.00 ± 0.054 | 4/3 | WT vs K419A/S420N | 0.0027 | Unpaired t-test |
|  | *Agap2<sup>-/-</sup>*<br>mCer-AGAP2-L<br>K419A/S420N | 0.417± 0.105 | 5/3 |  |  |  |
| SI: Figure 1 | Group | Mean ± SEM | n = coverslips<br>N = neuronal preparations | Comparison | P | Statistical test |
| 1B: AGAP2 | DIV 1 | 0.0613 ± 0.0183 | 3/3 | DIV 17 | N/A | N/A |
|  | DIV 4 | 0.321± 0.222 | 3/3 |  |  |  |
|  | DIV 7 | 0.613± 0.296 | 3/3 |  |  |  |
|  | DIV 11 | 0.586± 0.174 | 3/3 |  |  |  |
|  | DIV 14 | 1.063 ± 0.171 | 3/3 |  |  |  |
|  | DIV 17 | 1.00 ± 0.166 | 3/3 |  |  |  |
| 1B: Dynamin-1 | DIV 1 | 0.007 ± 0.001 | 3/3 | DIV 17 | N/A | N/A |
|  | DIV 4 | 0.200 ± 0.114 | 3/3 |  |  |  |
|  | DIV 7 | 0.652± 0.119 | 3/3 |  |  |  |
|  | DIV 11 | 0.846± 0.051 | 3/3 |  |  |  |
|  | DIV 14 | 0.874± 0.225 | 3/3 |  |  |  |
|  | DIV 17 | 1.00 ± 0.082 | 3/3 |  |  |  |
| 1B: Synaptophysin | DIV 1 | 0.008 ± 0.014 | 3/3 | DIV 17 | N/A | N/A |
|  | DIV 4 | 0.037 ± 0.009 | 3/3 |  |  |  |
|  | DIV 7 | 0.331 ± 0.185 | 3/3 |  |  |  |
|  | DIV 11 | 0.603 ± 0.118 | 3/3 |  |  |  |
|  | DIV 14 | 0.763 ± 0.232 | 3/3 |  |  |  |
|  | DIV 17 | 1.00 ± 0.060 | 3/3 |  |  |  |
| 1B: β-actin | DIV 1 | 0.609 ± 0.050 | 3/3 | DIV 17 | N/A | N/A |
|  | DIV 4 | 0.803 ± 0.079 | 3/3 |  |  |  |
|  | DIV 7 | 0.907 ± 0.119 | 3/3 |  |  |  |
|  | DIV 11 | 0.828 ± 0.036 | 3/3 |  |  |  |
|  | DIV 14 | 0.984 ± 0.047 | 3/3 |  |  |  |
|  | DIV 17 | 1.00 ± 0.060 | 3/3 |  |  |  |
| SI: Figure 2 | Group | Mean ± SEM | N = mice | Comparison | P | Statistical test |
| 2C | *Agap2<sup>+/+</sup>* | 276776 ± 4206 | 6 | *Agap2<sup>+/+</sup>* to *Agap2<sup>-/-</sup>* | <0.0001 | Unpaired t-test |
|  | *Agap2<sup>-/-</sup>* | 25382 ± 2989 | 6 |  |  |  |
| SI: Figure 3 | Group | Mean ± SEM | N= # of coverslips / N = # of neuronal preparations | Comparison | P | Statistical test |
| 3B | *Agap2<sup>+/+</sup>* | 18.95 ± 2.87 | 7/2 | *Agap2<sup>+/+</sup>* to *Agap2<sup>-/-</sup>* | 0.6206 | Unpaired t-test |
|  | *Agap2<sup>-/-</sup>* | 16.45 ± 3.99 | 7/2 |  |  |  |
| SI: Figure 4 | Group | Mean ± SEM | N= # of coverslips / N | Comparison | P | Statistical test |
|  |  |  | = # of neuronal preparations |  |  |  |
| 4A | *Agap2<sup>+/+</sup>* | 0.144 ± 0.012 | 3/3 | *Agap2<sup>+/+</sup>* to *Agap2<sup>-/-</sup>* | 0.9703 | Unpaired t-test |
|  | *Agap2<sup>-/-</sup>* | 0.145 ± 0.006 | 3/3 |  |  |  |
| 4B | *Agap2<sup>+/+</sup>* | 21.31 ± 3.760 | 3/3 | *Agap2<sup>+/+</sup>* to *Agap2<sup>-/-</sup>* | 0.8774 | Unpaired t-test |
|  | *Agap2<sup>-/-</sup>* | 22.81 ± 8.033 | 3/3 |  |  |  |
| 4C | *Agap2<sup>+/+</sup>* | 0.056 ± 0.05 | 3/3 | *Agap2<sup>+/+</sup>* to *Agap2<sup>-/-</sup>* | 0.6853 | Unpaired t-test |
|  | *Agap2<sup>-/-</sup>* | 0.083 ± 0.030 | 3/3 |  |  |  |

